# Eco-evolutionary trajectories of marine bacteria under seasonal environmental fluctuations

**DOI:** 10.64898/2026.12.17.774120

**Authors:** Hugo Doré, Clarisse Lemonnier, Johanne Aubé, Morgan Perennou, Christine Paillard, Loïs Maignien

**Affiliations:** Univ Brest, Ifremer, BEEP, F-29280 Plouzané, France; Univ Brest, CNRS, IRD, Ifremer, LEMAR, IUEM, Plouzané, France

## Abstract

Bacteria, with their short generation time, are a powerful tool to study evolution in action. Most of our knowledge of contemporary evolution of bacteria however comes from experimental evolution in controlled condition or relatively simple environments like the human gut. How bacteria evolve in more complex ecosystems, such as the soil or the ocean, remains poorly explored. Coastal temperate environments, which host a great microbial diversity and encompass strong seasonal variations in physico-chemical conditions and microbial community composition, are a good natural laboratory to study how marine bacteria respond to environmental fluctuations. Here, we use 8 years of monthly metagenomes of the MicroBrest time series (Bay of Brest, France) to explore the eco-evolutionary patterns of planktonic, free-living bacteria through a deep analysis of their intraspecific microdiversity. We show that persistent species (detected most of the year and maintaining larger populations) harboured a higher diversity of alleles than transient species (detected only episodically), with a more stable allelic composition over 8 years and a stronger effect of purifying selection. In addition, most persistent species displayed seasonal, predictable variations in allelic composition, indicative of an endless adaptive tracking of environmental fluctuations. The variety of eco-evolutionary patterns is illustrated with a few focal species, in which we explored the potential biotic and abiotic drivers of allelic variations. Our results suggest that the ecological strategy of a species, which dictates its demography (population size and dynamics) has a major impact on its eco-evolutionary dynamics: species able to maintain larger populations can accumulate microdiversity, allowing their rapid adaptation to environmental fluctuations, while species encompassing frequent bottlenecks might show less adaptability. Overall, the new results and concepts exposed here constitute a solid groundwork to incorporate evolution in the prediction of future bacterial community composition.

## Introduction

How fast do bacteria evolve in the wild? Bacteria are usually seen as fast-evolving organisms, as is commonly illustrated by the fast evolution of antibiotic resistance in lab-grown bacteria under an antibiotic selection pressure. Our knowledge of contemporary bacterial evolution mostly comes from two main sources: i) the study of pathogens, their phylodynamic and possible epidemic growth, as well as other host-associated microbes such as those constituting the gut microbiome and ii) experimental *in vitro* evolution of bacteria. The host-associated microbiome studies have shown that bacterial genetic adaptation can happen within the lifetime of the host (Zhao *et al*., 2019), or even within 6 months (Garud *et al*., 2019; Garud and Pollard, 2020), thus providing demonstration of a fast evolution. In the same line of evidence, experimental evolution of bacteria in controlled conditions, such as the long-term evolutionary experiment with *E. coli* (LTEE) (Lenski, 2023) has shown that adaptation to a specific growth condition is almost immediate and continues unbounded if the environment remains unchanged (Wiser *et al*., 2013). However, non-hypermutable strains accumulated on average only 75 nucleotide substitutions in their genome over the course 50000 generations (20 years), even though more than a billion mutation events have occurred (Tenaillon *et al*., 2016; Lenski, 2017). This low number of substitutions is mainly due to regular genetic sweeps by the most adapted genotype (clonal interference) and to the genetic drift imposed by the experimental setup.

As important as they are to understand the mechanics of evolution and that of epidemics, these results are unlikely to reflect the evolutionary dynamics of microbes in more complex environments such as the soil or the ocean (Barrett *et al*., 2005; Brennan and Logares, 2022): those face constant variations of environmental parameters and display a huge diversity of microbes, multiplying the selection pressures (both biotic and abiotic) and interactions influencing the evolution of a given species (Bell, 2010; Chen and Zhang, 2020; Brennan and Logares, 2022). In contrast, experimental evolution usually allows only one or a few parameters to vary through time, with only one or very few (co-)evolving strains. Host-associated bacteria live in a relatively stable, rich environment allowing for a rapid growth resulting in a fast evolution and have very specific demographics due to the transmission between hosts and colonization, which are likely to influence their evolution rate.

How does this compare to the evolutionary dynamics of bacteria in the oceans? Marine bacteria play major roles in biogeochemical cycles. If their adaptation happens at the same time scale as environmental changes, then their evolution must be considered when modelling the future of our oceans. It is thus of great importance to understand the modalities and the time scale governing the evolution of marine bacteria, which will inform us on whether and how they adapt to short and long-term changes of their environment, including climate change and other anthropogenic pressures. As the environmental and genomic complexity of marine ecosystems can hardly be reproduced in the lab, the study of the contemporary evolution of marine microbes requires new observations from natural samples through time series (Brennan and Logares, 2022; Stroud and Ratcliff, 2025). Such datasets remain very scarce as only a few time series with consistent genomic data over more than 2 years are available in freshwater systems (Bendall *et al*., 2016; Garcia *et al*., 2018; Hoetzinger *et al*., 2024; Rohwer *et al*., 2025), and six in marine systems (Hawai Ocean Time series (HOT), Blanes Bay Microbial Observatory (BBMO), Linnaeus Microbial Observatory (LMO), Banyuls Bay Microbial Observatory SOLA, USC Microbial Observatory MiCRO, San Pedro Ocean Time Series SPOT) (Galand *et al*., 2018; Pereira *et al*., 2021; Sjöqvist *et al*., 2021; Brennan and Logares, 2022; Hwang and Girguis, 2022; Auladell *et al*., 2023; Laperriere *et al*., 2025; Larkin *et al*., 2025; Latorre *et al*., 2025).

Metagenomes (the sequencing of all the DNA from a given sample) allow the study of the contemporary microbial evolution from natural samples, as they give access to large repertoires of intraspecific variations coexisting in the environment (Van Rossum *et al*., 2020; Simpson *et al*., 2025). In the past decade, new tools have been developed to resolve bacterial genomic microdiversity (that is, the allelic diversity within a species) from metagenomics data (Nayfach *et al*., 2016; Sjöqvist *et al*., 2020; Eren *et al*., 2021; Olm *et al*., 2021; Gregory *et al*., 2022; Van Rossum *et al*., 2022). These tools have been used to analyze the extent of intraspecific microdiversity, its spatial organization in various environments (Anderson *et al*., 2017; Garcia *et al*., 2018; Delmont *et al*., 2019; Crits-Christoph *et al*., 2020; Sjöqvist *et al*., 2021; Bouma-Gregson *et al*., 2022; Hwang and Girguis, 2022; Palomo *et al*., 2022; Dong *et al*., 2023; Kiefl *et al*., 2023; Trouche *et al*., 2023; Hoetzinger *et al*., 2024; Latorre *et al*., 2025), and in a few instances the contemporary evolution of bacteria in short or long-term time series (Bendall *et al*., 2016; Garcia *et al*., 2018; Anderson *et al*., 2021; Sjöqvist *et al*., 2021; Hwang and Girguis, 2022; Okazaki *et al*., 2022; Hoetzinger *et al*., 2024; Latorre *et al*., 2025; Rohwer *et al*., 2025). These studies notably explored the role of mutations, recombination, selection and genetic drift in shaping the structure of microdiversity and its evolution, with contrasted results depending on the ecosystem and organism studied (reviewed in part in (Simpson *et al*., 2025)).

In the oceans, the spatial distribution of bacterial intraspecies microdiversity has been analyzed for a handful of abundant taxa (Anderson *et al*., 2017; Delmont *et al*., 2019; Hwang and Girguis, 2022). Similarly, few studies have resolved temporal dynamics of bacterial microdiversity in the open ocean, mostly from BATS and HOT time series (Hwang and Girguis, 2022). In contrast, time-resolved dynamics has yet to be examined in coastal oceans settings, except for two recently submitted studies on the Mediterranean coast (Latorre *et al*., 2025; Huang *et al*., 2026). These environments are particularly interesting in this regard: while the open ocean is considered to be a relatively stable environment, coastal systems are highly variable. This is particularly true in temperate latitudes, where strong light and temperature seasonality generally comes with organic matter and inorganic nutrients variability linked to river runoffs. Temperate coastal environments are usually characterized by a period of high primary productivity in spring and summer starting with an intense phytoplankton bloom, and a lower productivity period in winter where nutrients are replenished. The analysis of the bacterial community composition in these environments has revealed its seasonality, with predictable species successions every year (Fuhrman *et al*., 2006; Gilbert *et al*., 2012; Teeling *et al*., 2012; Chow *et al*., 2013; Hatosy *et al*., 2013; Needham and Fuhrman, 2016). These studies have also shown that some species can thrive throughout seasonal cycles, which we will call *persistents*, while others show a peak in abundance at a specific period (often during the phytoplankton bloom) and fall below dectection limit otherwise (respectively called persistent and transient bacteria thereafter) (Chow *et al*., 2013; Teeling *et al*., 2016; Chafee *et al*., 2018, Lemonnier *et al*. submitted).

In this study, we aim at understanding the modalities of bacterial evolution in the coastal environment. Population genomics predicts that for ideal populations governed by drift, a larger population will maintain a higher diversity because the time to the fixation or loss of an allele is longer. In addition, a higher diversity could facilitate adaptation, by providing a standing pool of alleles readily available when the environment changes (Hermisson and Pennings, 2005; Barrett and Schluter, 2008). When the environment fluctuates rapidly, this adaptation from standing variation can take the form of *adaptive tracking*, where selection by fluctuating conditions leads to changes in allele frequency without fixation (Bell, 2010; Rudman *et al*., 2022).

In coastal areas, we hypothesize that the evolutionary dynamics of bacteria will depend on their ecological strategy. We expect that persistent bacteria maintaining a significant population size throughout the year will harbor higher microdiversity allowing them to adapt rapidly to seasonal fluctuations of the environment. In contrast, transient bacteria may display a more stochastic variation of their microdiversity, due to smaller population sizes.

To test these hypotheses, we explored the microbial microdiversity dynamics in the Bay of Brest time series (MicroBrest), a typical temperate coastal environment. We used metagenomics approaches to reconstruct dominant bacterioplankton populations and track their single nucleotide variations throughout an eight-year period.

## Material and Methods

### Sample collection and metagenome sequencing

In the frame of the genomics observatory MicroBrest, seawater was sampled bimonthly from Sainte-Anne du Portzic, at the entry of the Bay of Brest (48.358° N 4.552° W), from July 2014 to December 2021 as described elsewhere [ref Lemonnier et al]. Sampling was synchronized with the SOMLIT observatory (Service d’Observation en Milieu Littoral, https://www.somlit.fr/), which measures a large set of physico-chemical and biological parameters weekly since 1998 (Lheureux *et al*., 2021) (Supp. Fig. 1 and Supp. Table 1). These parameters were retrieved for the dates corresponding to metagenome sampling from the official SOMLIT data request portal (https://www.somlit.fr/demande-de-donnees/) and are also available from SEANOE (https://doi.org/10.17882/91173). Briefly, water was sampled with a Niskin bottle and transferred to the laboratory within 30 min with clean carboys. From 2014 to October 2021, water was sequentially filtered on 10 μm and 3μm polycarbonate filters (Millipore) followed by 0.22 μm Sterivex filters. Starting in October 2021, water was filtered sequentially on two 142 mm stainless steel filter holders holding a 3 μm polycarbonate filter and a 0.22 μm polyethersulfone filter (Millipore).

0.22 μm filters, holding the 0.22 – 3 μm size fraction corresponding to small free-living planktonic microorganisms and enriched in prokaryotes were used to prepare Illumina shotgun metagenomic libraries. DNA was extracted by the phenol-chloroform method and libraries were prepared following the TruSeq Nano DNA library prep kit instructions (Illumina), as described in Lemonnier *et al*. (submitted). A first batch of libraries (2014-2017) was sequenced on an Illumina NextSeq500 (2×150bp) at the Josephine Bay Paul Center (Woods Hole, USA) and a second batch (2016-2021) at the Genoscope (France) on an Illumina NovaSeq (2×150 bp), with an intended sequencing depth of 100 million read pairs per sample (Supp. Table 1).

Note that there is an overlap on the period covered by the two sequencing batches, between January 2016 and April 2017. From January 2016 to May 2016, different dates were chosen between sequencing batches, increasing the frequency to bimonthly metagenomes. Between June 2016 and April 2017, the same samples were sequenced in both batches to evaluate reproducibility. As we saw no evidence of a reproducibility issue, when a sample was sequenced twice, only one sequencing run was used in subsequent analyses, as indicated in Supp. Table 1. Note that for time series decomposition analysis, a regular sampling period is needed, so only 1 sample per month was included, as indicated in Supp. Table 1.

### Selection of reference Metagenome-Assembled Genomes (MAGs) and metagenome recruitment

The set of reference genomes consisted of a collection of 526 medium- and high-quality MAGs reconstructed from metagenomes sampled in the Bay of Brest and the Iroise Sea and described in (Lemonnier *et al*. submitted). The complete list of MAGs is available as Supp. Table 2. These MAGs were previously imported into anvi’o v8 (Eren *et al*., 2021) as a single ‘contigs database’ and functionally annotated using a suite of annotation databases (Lemonnier *et al*. submitted): the NCBI COG database (2014 release (Galperin *et al*., 2015)), the KEGG database with GhostKOALA (Kanehisa *et al*., 2016) and the PFAM database (Bateman *et al*., 2004). Further functional annotation of membrane transporters was performed using DIAMOND (Buchfink *et al*., 2015) against the TCDB database (Saier *et al*., 2021). Peptidases and CAZymes were retrieved using DIAMOND and dbCAN against MEROPS (Rawlings *et al*., 2018) and CAZy (Drula *et al*., 2022) databases, respectively. The MAGs and their functional annotations are available as an Anvi’o ‘contigsDB’ at Zenodo https://doi.org/10.5281/zenodo.23492034. MAGs taxonomy was assigned using GTDB-tk v1.1.0 with reference package r89 (Chaumeil *et al*., 2020).

Reads from all MicroBrest metagenomes were mapped to the MAG collection using Bowtie2 v2.3.4.3 (Langmead and Salzberg, 2012) and imported into anvi’o v8 with *anvio-profile* with option *--profile-SCVs*, and the resulting anvi’o ‘profile databases’ were merged into a single profile database (*anvi-merge*) containing all mapping information. The mean coverage and detection (also known as breadth of coverage) were retrieved for each MAG in each sample. For the purposes of this study, MAGs were further selected to keep only MAGs with sufficient coverage to perform microdiversity analyses. A MAG was kept when it showed more than 20x mean coverage in at least 5 samples, when considering only samples where detection was over 20%. Finally, as the MAG collection was initially dereplicated at 98% identity, and to ensure fair competitive recruitment and avoid biases in Single Nucleotide Variants detection, we removed pairs of MAGs showing > 95% Average Nucleotide Identity (ANI). This resulted in a final list of 149 MAGs for microdiversity analyses.

### Classification of persistent and transient MAGs

The 149 MAGs were classified into “persistents” and “transients” based on empirically determined cut-offs. After applying a 20% detection filter, MAGs with at least 10x coverage in at least 6 different months of the year in more than 4 different years were classified as “persistents”, and the others as “transients” (Fig. 1). This classification resulted in 54 persistents and 95 transients.

**Figure 1.**
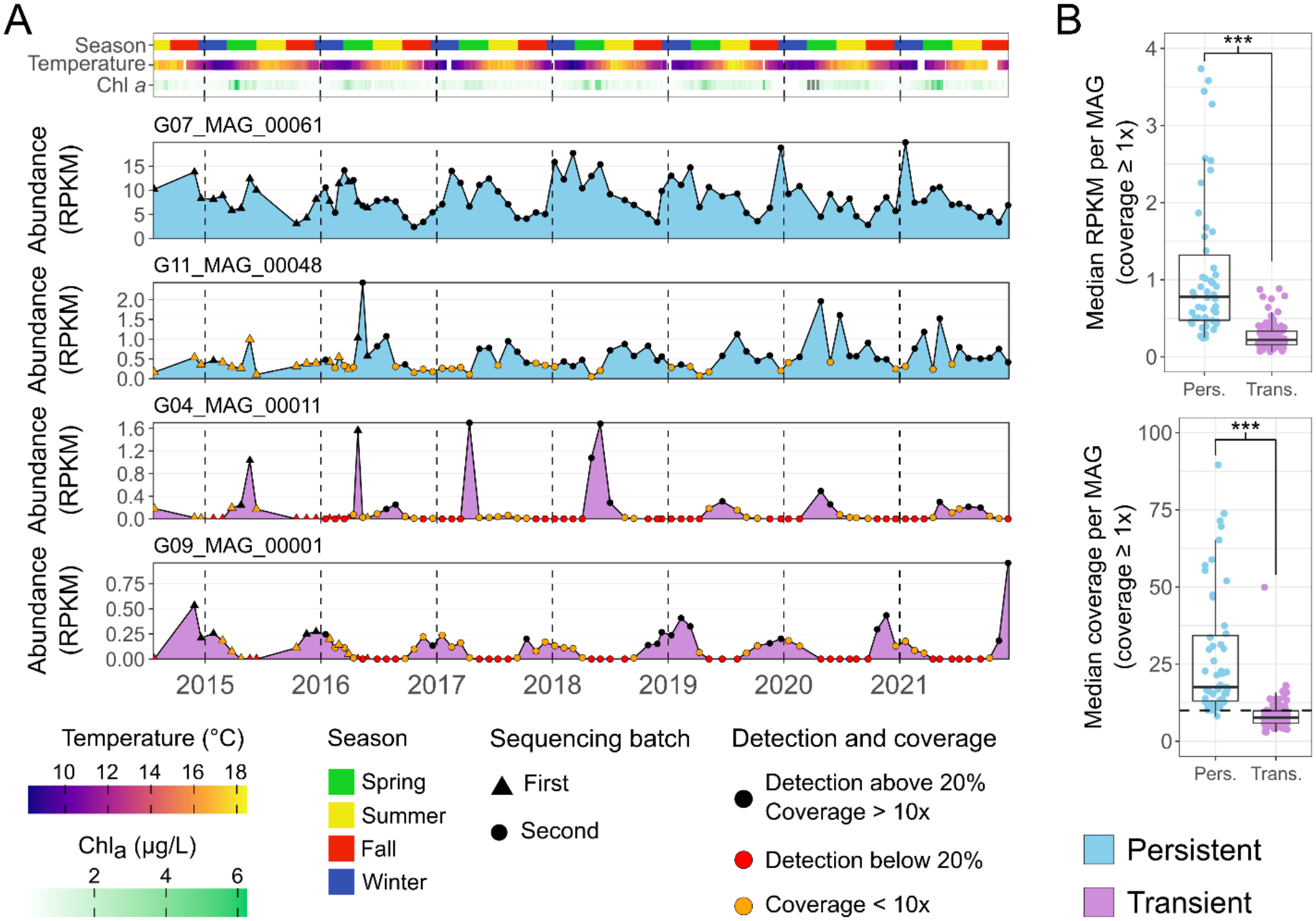
Categorization of MAGs into persistents and transients. A. Example relative abundance profiles (RPKM) for two persistent MAGs (blue) and two transient MAGs (purple). After applying a 20% detection filter, MAGs with at least 10x coverage in at least 6 different months of the year in more than 4 different years were classified as “persistents”, and the others as “transients”. Samples for which detection was below 20% are in red, those with detection above 20% but coverage below 10x are in orange. The top panel indicates the season, the temperature and the chlorophyll a concentration. B. Comparison of relative abundance and coverage between persistent and transient species. Median RPKM (top) and median coverage (bottom) are shown for each MAG. To ensure a fair comparison between transient and persistent MAGs, the median was computed by only considering samples where the MAG’s detection was above 20% and the coverage above 1x. Outliers with a high coverage or RPKM were removed, the full data is displayed in Supp. Fig. 2. *** indicates significant differences (Kruskal-Wallis test, p-value < 0.001).

### Microdiversity analyses

Microdiversity analyses were performed with Anvi’o v8 and inStrain v1.9.1 (Olm *et al*., 2021). Anvi’o was used to estimate the fixation index F_ST_ between pairs of samples. The merged ‘profile database’ was split into 149 individual databases with ‘anvi-split’, then variability profiles containing the abundance of each single-nucleotide variant in these samples were computed with *anvi-gen-variability-profile* with options *--engine NT --min-occurrence 5 --quince-mode --compute-gene-coverage-stats*. Finally, for each MAG the list of samples where it reaches 5x coverage was extracted, and the F_ST_ was computed from variability profiles for every pair of samples with *anvi-gen-fixation-index-matrix* with option --*min-coverage-in-each-sample 5*. After noticing unexpected F_ST_ values for low coverage samples, we kept only F_ST_ estimates when both samples showed a mean coverage above 15x.

For each of the 149 MAGs, inStrain was used to estimate nucleotide diversity (π=1-(a^2^+t^2^+c^2^+g^2^), with a, t, c and g the proportion of each nucleotide among reads at a given position in the genome) at the genome and gene levels, as well as the gene-level pN/pS (the expected ratio of non-synonymous to synonymous variants) in each sample (*instrain profile* with options *--min_read_ani 0.95 --min_mapq -1 --min_cov 10 --min_freq 0.05 --fdr 1e-06 --rarefied_coverage 10* and otherwise default parameters). This command also gives information on the location of each detected SNV and its effect on protein sequence (synonymous (S) or non-synonymous (NS)). inStrain output was filtered to keep only results for samples where inStrain-calculated depth of coverage was above 10x.

*instrain compare* (options *--min_cov 10 --min_freq 0.05 --fdr 1e-06 --include_self_comparisons --coverage_treshold 0.25*) was then used to compare samples and retrieve allele counts for all positions of a MAG where an SNV was called in at least one sample. A custom python script was developed to filter the outpout of *instrain compare* to keep only SNV positions where a minor allele reached 10% frequency in at least 10 samples, and then extract i) a matrix of major allele frequency (MAF) for all remaining SNVs in all samples, ii) a matrix of minor allele frequency (mAF), iii) a matrix of popular-consensus allele frequency (CAF), reporting the frequency of the allele that was the major allele in a majority of samples and iv) a matrix containing the frequency of all possible alleles of each remaining SNV in all samples.

### Classification of alleles into population-like clusters

For the MAGs selected for in-depth analysis, alleles were clustered based on their allele frequency temporal patterns (Hoetzinger *et al*., 2024). Samples in which more than 50% of the SNVs could not have an allele frequency determined (usually due to low coverage) were discarded, then only alleles for which allele frequency was determined in more than 50% of the remaining samples were kept. 20% of remaining alleles were randomly chosen to create a distance matrix using Euclidean distance or Spearman correlation distance in R v4.5.0, and clustered with the function *hclust* and the *ward.D2* algorithm. For persistent species, the number of population-like clusters was determined with DESMAN (Quince *et al*., 2017) (see below) while for transient species, it was determined solely based on the result of the clustering. The remaining 80% of alleles were then assigned to a population using the k-nearest neighbors based on Euclidean or Spearman correlation distance using function *find_knn* in the *knn.covertree* package, with k=10 and using a majority rule to assign a cluster to an allele.

DESMAN was run on G06_MAG_00026 and G02_MAG_00036 following the user guide, using as core genes the 71 universal single-copy core genes annotated by Anvi’o. The haplotype inference was run for up to 10 haplotypes for G06_MAG_00026 and up to 30 haplotypes for G02_MAG_00036, with 10 replicates by inference. The best run was selected with DESMAN script *resolvenhap.py* yielding a number of 6 “halplotypes” for G06_MAG_00026 and 4 “haplotypes” for G02_MAG_00036.

### Estimation of recombination levels

Linkage disequilibrium (LD) is a measure of the association of genes, or alleles, in a population: it measures how much the frequency of alleles at locus A is dependent on the frequency of alleles at locus B. Alleles of two genes that are physically close to each other (i.e., in genetic linkage) are more likely to be associated. Recombination breaks this physical linkage, decreasing LD. The further are two genes from each other, the more likely is recombination to occur between them. Consequently, the decay of LD with the distance between two loci is a proxy of the level of recombination.

inStrain calculates various metrics of LD between pairs of SNV sites (r^2^, r^2^_norm, D’, D’_norm). Inspired by previous work aiming at calculating estimators of LD decay (Vos *et al*., 2017), a python script was developed to evaluate LD decay from inStrain output. Only LD values that were estimated at a distance below 150 bp (i.e. on the distance covered by a physical read) were considered. LD decay is estimated for each MAG in each sample, only if at least 50 LD values between pairs of SNVs were generated by inStrain. Then, LD values are distributed based on the distance between loci into 5bp “distance chunks” and a user-defined quantile is applied to each chunk: we took the median for r^2^ and r^2^_norm, and the 5% quantile for D’ and D’ norm. Finally, an exponential decay function is fitted to the data (quantile value per chunk as a function of distance between loci). The estimates of LD that are calculated are the decay coefficient of the exponential function, the initial slope of the fitted exponential, and the value where the fitted exponential reaches half of the LD value observed at a distance of 0 bp (LD_0, ½_). Note that if the LD value is constant for low distances, the exponential is fitted starting from the breaking point where LD starts to decrease. The LD decay estimates were filtered to keep only cases where the R^2^ of the exponential fit was above 0.5.

### Identification of factors potentially driving seasonal or long-term adaptation in persistent species

For G02_MAG_00036, we focused on the two clusters of alleles with opposite dynamics based on Euclidean distance clustering. The median allele frequency of each cluster was computed and correlated to environmental parameters. The time-series of median allele frequency was then decomposed using the method of seasonal decomposition of time series by loess (Cleveland *et al*., 1990) with the function *stlplus* in R package stlplus v0.5.1 (options *n.p=12, s.window = “periodic”, t.window = 25*). The seasonal and the trend components were then independently correlated to environmental parameters and predicted with a linear regression. To identify genes of interest carrying adaptations specific to each intraspecies population (alelle cluster), we reasoned that the most adaptative variants would have a high allele frequency within their population (compared to other alleles in the same cluster). SNVs were filtered to keep only those whose median allele frequency was above the 90% quantile of the cluster (top 10% median allele frequency). Then non-synonymous (NS) variants were identified based on inStrain results. Note that if there are more than 2 alleles at a given SNV position in a sample, inStrain does not report the S/NS effect, and only SNVs that were unambiguously NS were kept. Finally, the number of such top 10% NS alleles per gene was counted, and genes were ordered by the fraction of such alleles they contain. In order to identify genes that would be under diversifying selection within the timeframe of the 8-years time series, a linear model was fitted to the pN/pS ratio of each gene over time, and genes showing a p-value < 0.01 were kept.

For G06_MAG_00026, since no obvious allele clusters could be defined, our analysis focused on the seasonal variation of gene-level nucleotide diversity (gene π). A reduced gene π indicates that one or some alleles are increasing in frequency, revealing a possible selection pressure. The auto-correlation function of gene π across time with a lag of 12 months (acf_12) was computed for all genes, and the significance of seasonality was assessed with the Ljung-box test (function *Box.test* with options *type=”Ljung”, lag=12*). After manual inspection of allele frequencies in genes showing a high seasonality in gene π, we noticed that changes of coverage on contig ends seemed to impact the estimation of nucleotide diversity, leading to seasonal variations. Genes located on a contig end were thus discarded from the analysis. Among the genes not located on contig ends, we finally selected those showing a significant auto-correlation (p-value < 0.01) and the strongest seasonality (acf_12 > mean(acf_12) + 2 * sd(acf_12)).

### Evolutionary patterns in transient species

The evolutionary patterns of transient species were assessed by analyzing the changes in MAF and CAF. SNVs showing an increase of MAF (indicating that the major allele is progressing towards fixation) or a decrease of MAF (indicating that one or several minor alleles are increasing in frequency), were identified by fitting a linear regression to MAF. We considered that a new allele appeared during the 8-year time series and increased in frequency at a given SNV position when the SNV had a MAF = 1 in the 4 first samples where the species was detected, a MAF < 1 in the remaining samples, and a significant linear decrease of MAF. We considered that an allele got fixed at a given SNV position when the SNV had a MAF < 0.9 in the 4 first samples where the species was detected, a MAF = 1 in the last 4 samples where the species was detected, and a significant linear increase of MAF.

## Results

### Temporal dynamics of bacterial species in the MicroBrest time series

In order to study the impact of ecological strategies and relative population size on the microdiversity of coastal bacterial species, we used metagenomics data from the MicroBrest time series. This dataset gathers 100 metagenomes sampled monthly between 2014 and 2021 at a coastal site located at the entry of the Bay of Brest (France) (Lemonnier, 2019, Lemonnier *et al*. submitted) (Supp. Table 1). All samples were taken at high tide with a strong influence of water from the Atlantic Ocean. The sampling site undergoes strong seasonal variability characteristic of such temperate latitudes, with a phytoplankton bloom depleting the macronutrients (N, P) in spring when temperature and daylight duration increase, and a replenishment of these macronutrients in winter due to river runoffs and remineralization (Supp. Fig. 1). Heavy winter rainfalls also induce temporary changes in salinity (Poppeschi *et al*., 2021).

Metagenome Assembled Genomes (MAGs) were reconstructed and manually curated from monthly samples taken between 2014 and 2016 (Supp. Table 1) and dereplicated at 98% identity, yielding a collection of 526 good and medium quality MAGs presented elsewhere (Supp. Table 2) (Lemonnier *et al*. submitted). Each of these dereplicated MAGs can be considered as the representative (consensus) sequence of a species, and we will thereafter use the term species to designate the populations they represent. 149 species were selected based on their coverage in the 2014-2021 period to analyze their microdiversity and separated into two categories based on their temporal dynamics: those detected with at least 10x coverage in at least 6 different months of the year in more than 4 different years were classified as “persistents”, and the others as “transients” (Fig. 1, Supp. Table 2). This classification resulted in 54 persistents and 95 transients. We posit that these two categories correspond to different ecological strategies with distinct minimal population sizes, with transients undergoing more drastic changes in local demography, since they remain below detection level for several months per year. Conversely, persistents maintain significant population sizes throughout the seasonal cycles (Fig. 1 and Supp. Fig. 2).

### Persistent species are more diverse, have a more stable microdiversity and undergo stronger purifying selection

We first tested the hypothesis that persistent species encompass a higher genetic diversity than transient species. To do so, we computed the nucleotide diversity π (the probability for two reads to harbor different nucleotides at a given site, averaged genome-wide) of each species in each sample using inStrain (Olm *et al*., 2021) (Supp. Fig. 3). The species in our dataset displayed a wide range of nucleotide diversity. The lowest observed species-median π were 0.0011 for species G03_MAG_00011 (Archaea, *Poseidonia sp.*) and 0.0016 for the Pelagibacteraceae (*Pelagibacter_A sp.*) G07_MAG_00058, which are similar to the values observed in biofilms thought to undergo mainly clonal growth (Bouma-Gregson *et al*., 2022; Doré *et al*., 2024). The highest species-median π was 0.018 for G01_MAG_00055 (Alphaproteobacteria, Puniceispirillaceae, UBA4588 *sp.*) and G03_MAG_00030 (Rhodobacteraceae *HIMB11 sp002457115*), in par with the diversity observed across a whole meadow for the most diverse soil bacterial species (Crits-Christoph *et al*., 2020). It must be noted that some species showed a strong variability of π depending on the sample, while others had a remarkably stable π (Supp. Fig. 3).

In comparison to transient species, persistent ones exhibited a significantly higher diversity (Kruskal-Wallis test, *p* = 0.0002, Fig. 2), thus supporting our hypothesis. To further explore the composition of this intraspecific microdiversity, we computed the fixation index F_ST_ between each pair of time points for each species. A low F_ST_ indicates that the two samples have similar allele compositions, while a high F_ST_ is the result of diverging allele compositions. In a time series like ours, the median of F_ST_ values across all time point comparisons for a given species can be used as a measure of the stability of allele composition over time. A significantly lower median F_ST_ was observed for persistents than for transients (Kruskal-Wallis test, *p* = 0.0008), indicating that the composition of the microdiversity was more stable for persistent species (Fig. 2).

**Figure 2.**
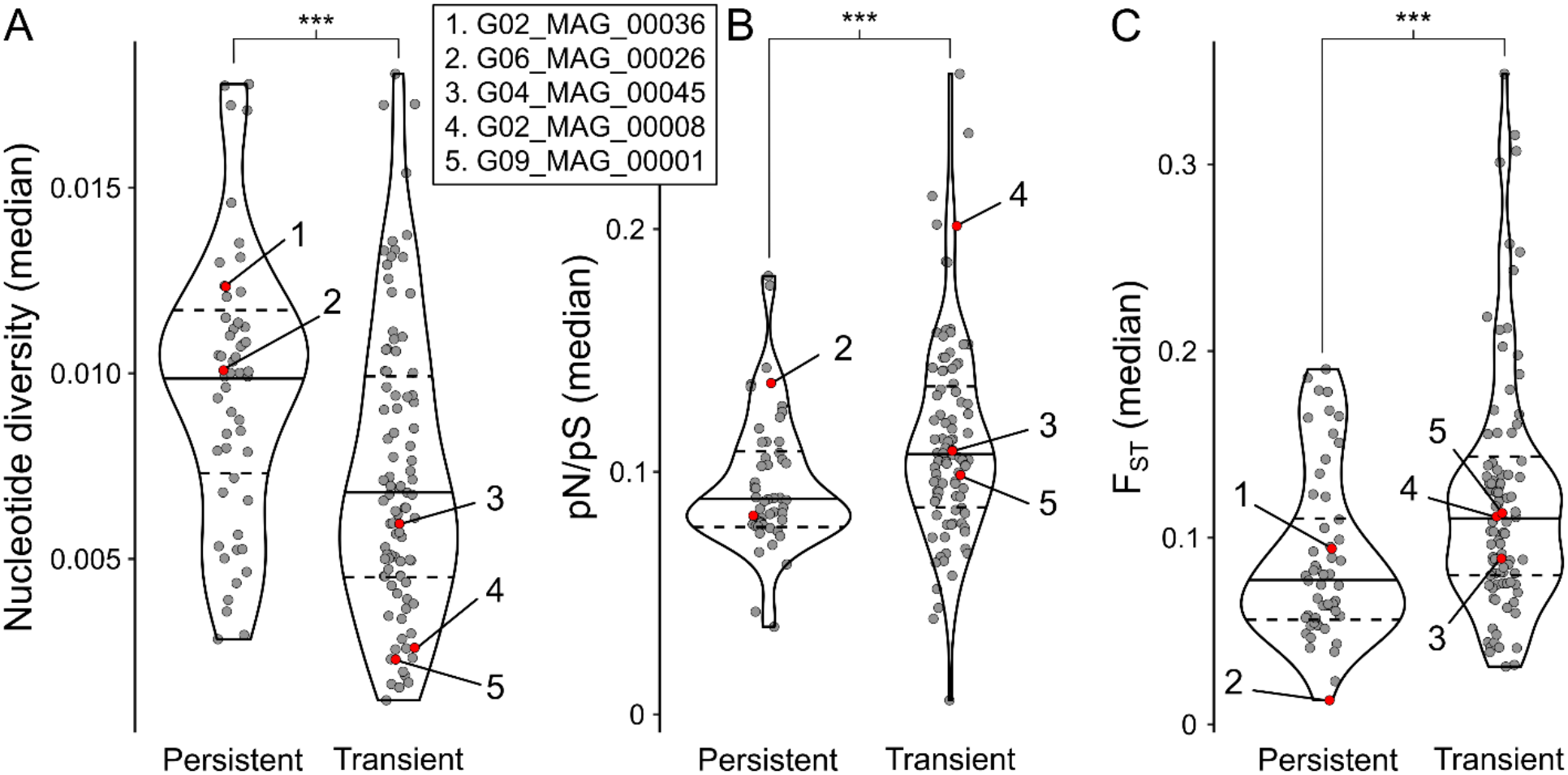
Differences between persistent and transient species in the microdiversity distribution. A. Distribution of median nucleotide diversity values for Persistent and Transient MAGs. B. Distribution of median pN/pS values for Persistent and Transient MAGs. C. Distribution of median F_ST_ values for Persistent and Transient MAGs. Dashed lines indicate 25% and 75% quartiles, and the solid horizontal line indicates the median. *** indicates significant differences (Kruskal-Wallis test, p-value < 0.001). Examples developed in the main text are colored in red.

Finally, we tested whether there was a difference in the level of purifying selection (selection against deleterious mutations) between the two categories of species, using as a proxy the median ratio of nonsynonymous (N) to synonymous (S) population-level variants (pN/pS) ratio of all genes of a MAG across the time series, which measures the bias of observed SNVs in a gene towards S or N mutations Schloissnig *et al*., 2012; Olm *et al*., 2021). We found a significantly lower pN/pS ratio for persistent species (Kruskal-Wallis test, *p* = 0.0023), indicative of a stronger purifying selection (Fig. 2).

Overall, these results demonstrate that in persistent species, the maintenance of a significant population size throughout the year results in a higher diversity with a more stable allelic composition driven by a strong purifying selection. In contrast, the strong seasonal declines of population size in transient species likely induce repetitive genetic bottlenecks, reducing their genetic diversity and limiting the effect of purifying selection, allowing for more slightly deleterious non-synonymous variants to be maintained.

### Persistent species exhibit seasonality in allelic composition

To understand how intraspecific diversity was distributed through time, we explored the dynamics of allele composition by examining the F_ST_ values as a function of time difference between each sample pair. For all persistent species but 8, it was possible to fit a sine curve with a period close to 365 days (fitted period within [335-395] days), revealing a cyclic annual variation in allele composition (examples are shown on Fig. 3). However, we observed variability in the amplitude of the change in F_ST_. A group of 14 species showed a higher median F_ST_ (above the 75% quantile), with F_ST_ values reaching up to 0.84 (Fig. 2). Besides these seasonal variations, 47 of the 54 persistent species also show an overall linear increase of F_ST_ with time (linear regression, p-value < 0.01), with a mean slope of 4.7*10^-3^ F_ST_ units per year.

**Figure 3.**
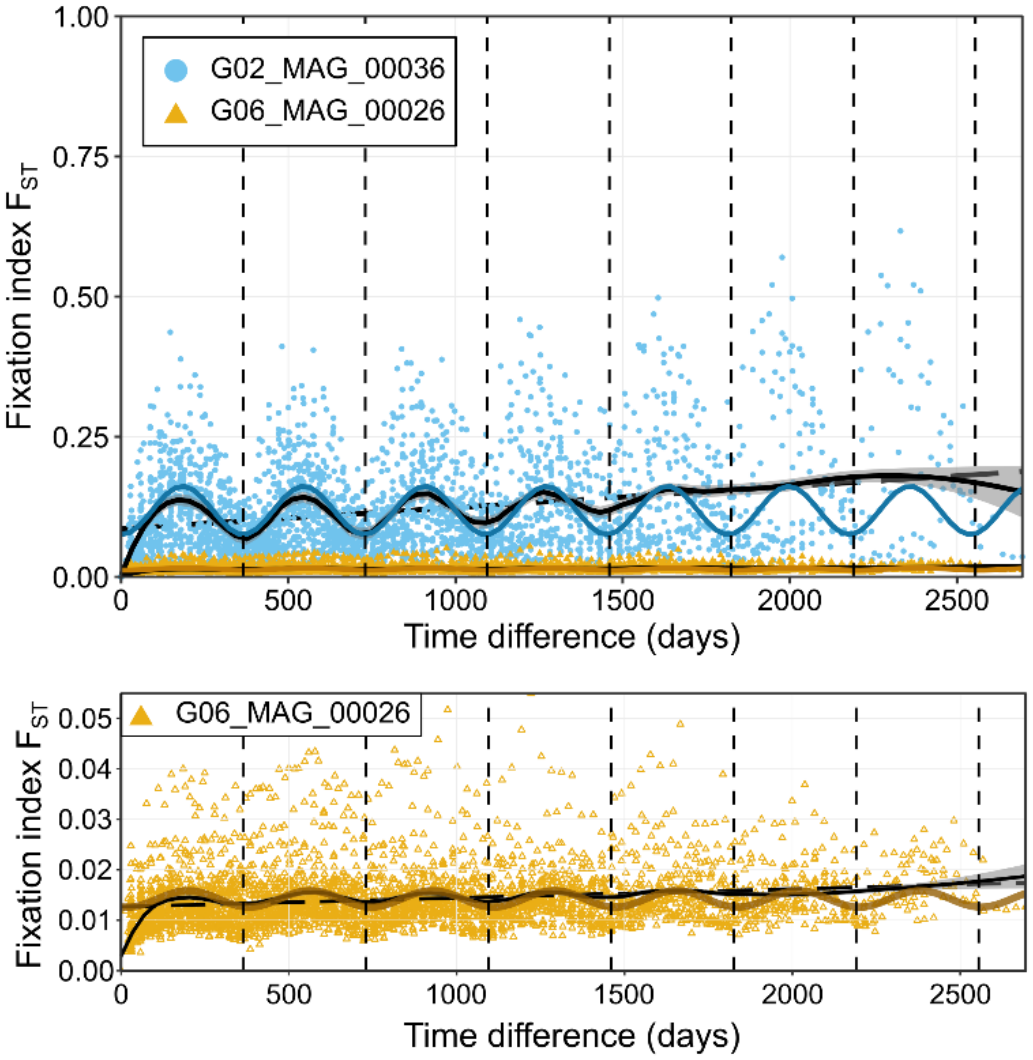
Seasonality of allelic composition in two persistent species. Values of F_ST_ for pairs of samples are shown as a function of time difference for G02_MAG_00036 (blue) and G06_MAG_00026 (orange). The lower panel shows a close-up view on G06_MAG_00026. Solid colored lines correspond to a sin curve fitted to the data. For each MAG, the solid black lines correspond to a loess smoothing (span = 0.2) with the 95% confidence interval shaded in grey and the dashed line to a linear model fit.

In order to understand what could drive the difference in the amplitude of seasonal allelic change between persistent species, we compared two species showing opposite F_ST_ levels. G02_MAG_00036 is a Flavobacteriaceae, a family well studied in coastal areas in particular for its association to phytoplankton blooms (e.g. (Hahnke and Harder, 2013; Williams *et al*., 2013; Krüger *et al*., 2019)) and belongs to GTDB genus MS024-2A, a member of the abundant and ubiquitous marine NS5 group (Priest *et al*., 2022). The second species, G06_MAG_00026, is a member of Rhodobacteraceae (*Amylibacter* sp.), and is the MAG with the highest relative abundance in our dataset. G02_MAG_00036 showed a strong seasonality in F_ST_ (median F_ST_ = 0.094, maximal F_ST_ = 0.617), while G06_MAG_00026 had the lowest and most stable F_ST_ through time (median F_ST_ = 0.013, maximal F_ST_ = 0.055; Fig. 2 and Fig. 3).

In G02_MAG_00036, the seasonality in allele composition was accompanied by changes in nucleotide diversity. At the beginning of the time series, we observed a small decrease of nucleotide diversity in winters 2014-2015 and 2015-16 (December to February). The nucleotide diversity was then relatively stable throughout 2016 and 2017, and a clear drop was observed every year in spring from 2018 to 2021, coinciding with the phytoplankton bloom (Fig. 4). This seasonal change in the diversity level is also visible in the major allele frequency (MAF) of single-nucleotide variant (SNV) sites: the majority of SNV sites show an increase in MAF in spring between 2018 and 2021, suggesting that a specific haplotype was strongly dominating over the others at this time of year (Supp. Fig. 4).

**Figure 4.**
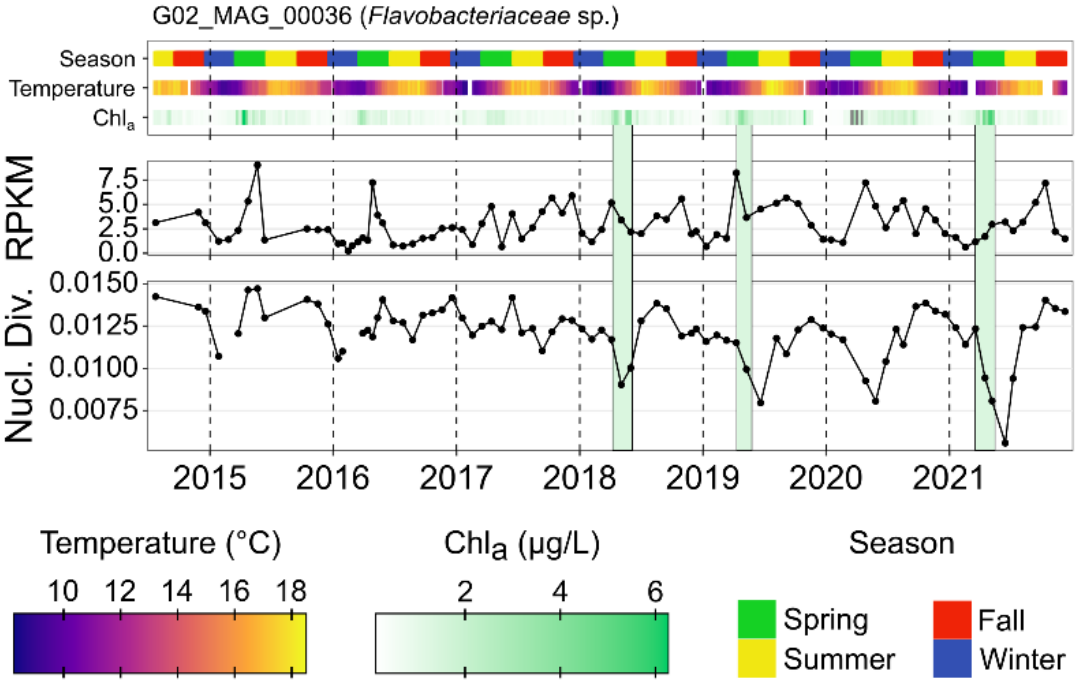
Abundance and nucleotide diversity variations for G02_MAG_00036. The upper panel indicates temperature and chlorophyll a concentration at the sampling site. Green shaded areas highlight the phytoplankton bloom from visual analysis of chlorophyll a concentrations for years 2018, 2019 and 2021.

To further understand the dynamics of this species’ microdiversity, we aimed at regrouping all the alleles showing similar dynamics. A DESMAN analysis (Quince *et al*., 2017) indicated that the most likely number of haplotypes in this species was 4, so we clustered alleles into 4 classes based on their profile of allele frequency across the time series (Fig. 5). Two of these classes of alleles show strong, opposite seasonal variations in allele frequency, and explain the nucleotide diversity described above: one tends to dominate in winter (cluster 4, Fig. 5), and the second in spring and summer (cluster 2, Fig. 5). Besides these seasonal variations the spring-dominating class has been progressively increasing in frequency throughout the time series. The two other classes regroup alleles that remain at low frequency (cluster 3, Fig. 5) or very high frequency (cluster 1, Fig. 5).

**Figure 5.**
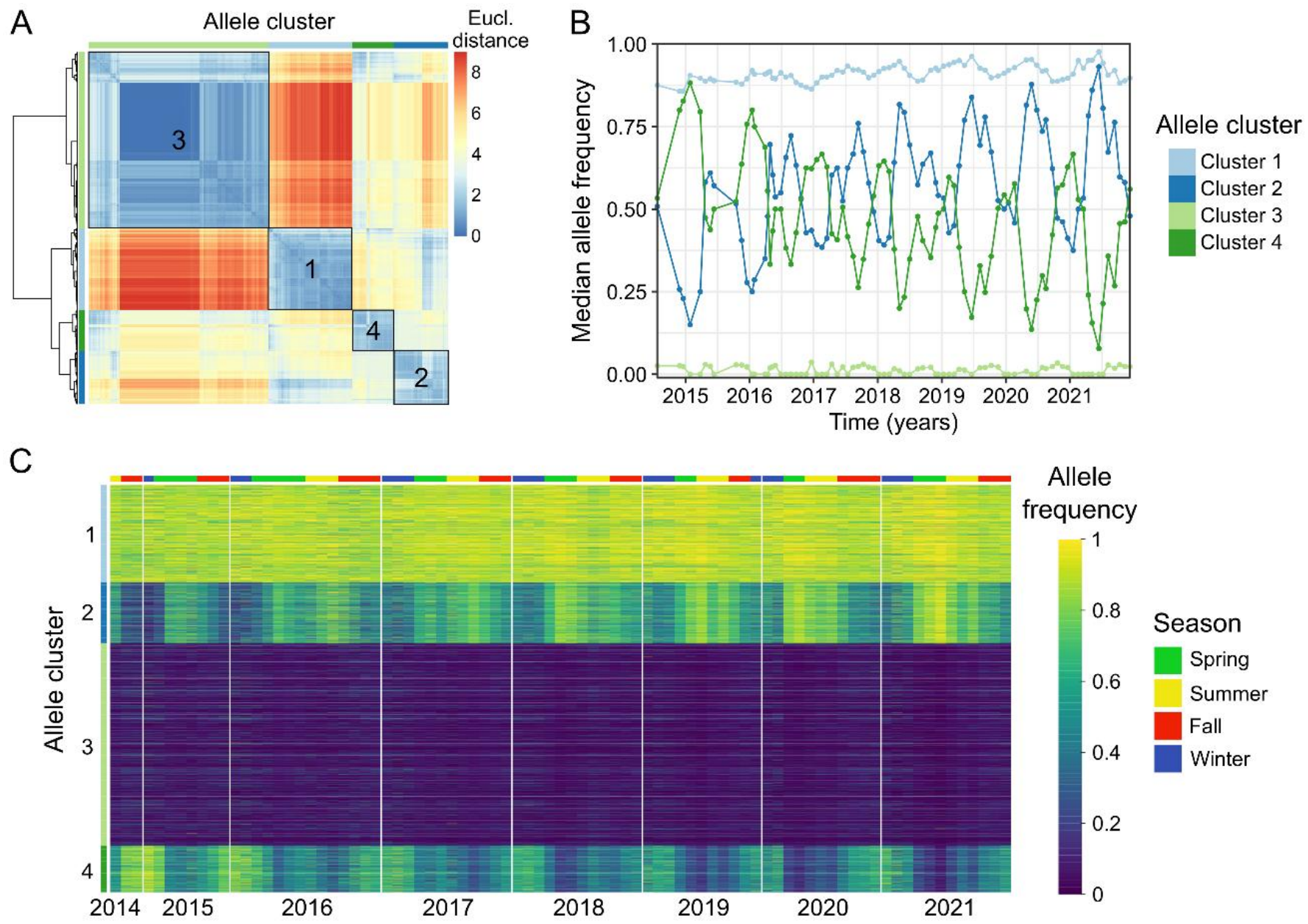
Temporal microdiversity patterns for the Flavobacteriaceae G02_MAG_00036. Individual alleles were clustered based on their allele frequency profile using Euclidean distance. A. Heatmap of Euclidean distance showing the 4 clusters of alleles. Each row and each column represent an allele at a variable position in the genome (there are multiple alleles for each variable position). For computational reasons, the heatmap shows random 31420 alleles out of the 157099 alleles detected (20%). B. Variation of the median allele frequency for each of the 4 clusters of alleles across the time series. C. Heatmap of allele frequency across time. All alleles are shown, grouped by cluster as indicated on the left. The top row depicts seasons. A similar analysis using correlation distance is shown as Supp. Fig. 5.

G02_MAG_00036 is thus composed of two populations with opposite seasonal patterns, which have different alleles at a set of 17688 positions. Almost every gene in the genome has at least one position with a different allele in each population (1505/1638 genes, 91%; among which 1214 genes show at least 1 position with non-synonymous variants), which indicates a relatively ancient divergence. Each of these populations encompasses a diversity of haplotypes, as illustrated by the low frequency alleles. These results suggest that this species evolves by a short-term seasonal alternation of incomplete whole genome sweeps, where one population partially replaces the other, though migration cannot be ruled out. An additional long-term soft genomic sweep of the spring-dominating population is ongoing, which is tempered by seasonal variability of environmental conditions, allowing the winter-dominating population to maintain itself.

In G06_MAG_00026, the very stable F_ST_ is mirrored by a very stable nucleotide diversity, with only a slight increase (minimum: 0.0092, maximum: 0.011) in spring and summer (Fig. 2 and Supp. Fig 6). Similarly, the MAF is stable for most SNV sites (Supp. Fig. 4). Nevertheless, some SNV sites showed variations in MAF, indicating that alternative alleles change in frequency in some parts of the genome (Supp. Fig. 4). DESMAN predicted 6 haplotypes, but classifying the alleles was unsuccessful, likely due to a higher diversity of independent haplotypes (Supp. Fig. 7).

This pattern of microdiversity in which alleles change in frequency independently could be explained either by gene-specific (or allele-specific) sweeps, where recombination allows some specific alleles of a gene to increase in frequency independently from the rest of the genome, or by a mix of a very high number of coexisting genotypes, each evolving independently.

### Recombination metrics cannot explain the observed microdiversity patterns

Homologous recombination breaks the genetic linkage between alleles, shuffling alleles in a similar fashion as meiotic recombination in sexual Eukaryotes. For this reason, different levels of recombination could explain the occurrence of either whole-genome or gene-specific sweeps (Shapiro *et al*., 2016). We chose to evaluate the level of recombination by measuring the decay of linkage disequilibrium (LD) with genetic distance, a faster decay being indicative of a higher recombination level. The recombination level appeared to be slightly higher in transient species than in persistent species, but with low statistical support (Fig. 6). Hence, the observed level of intraspecific recombination does not seem to be linked to the ecological strategy, but rather to be specific to each species and its recent evolutionary history.

**Figure 6.**
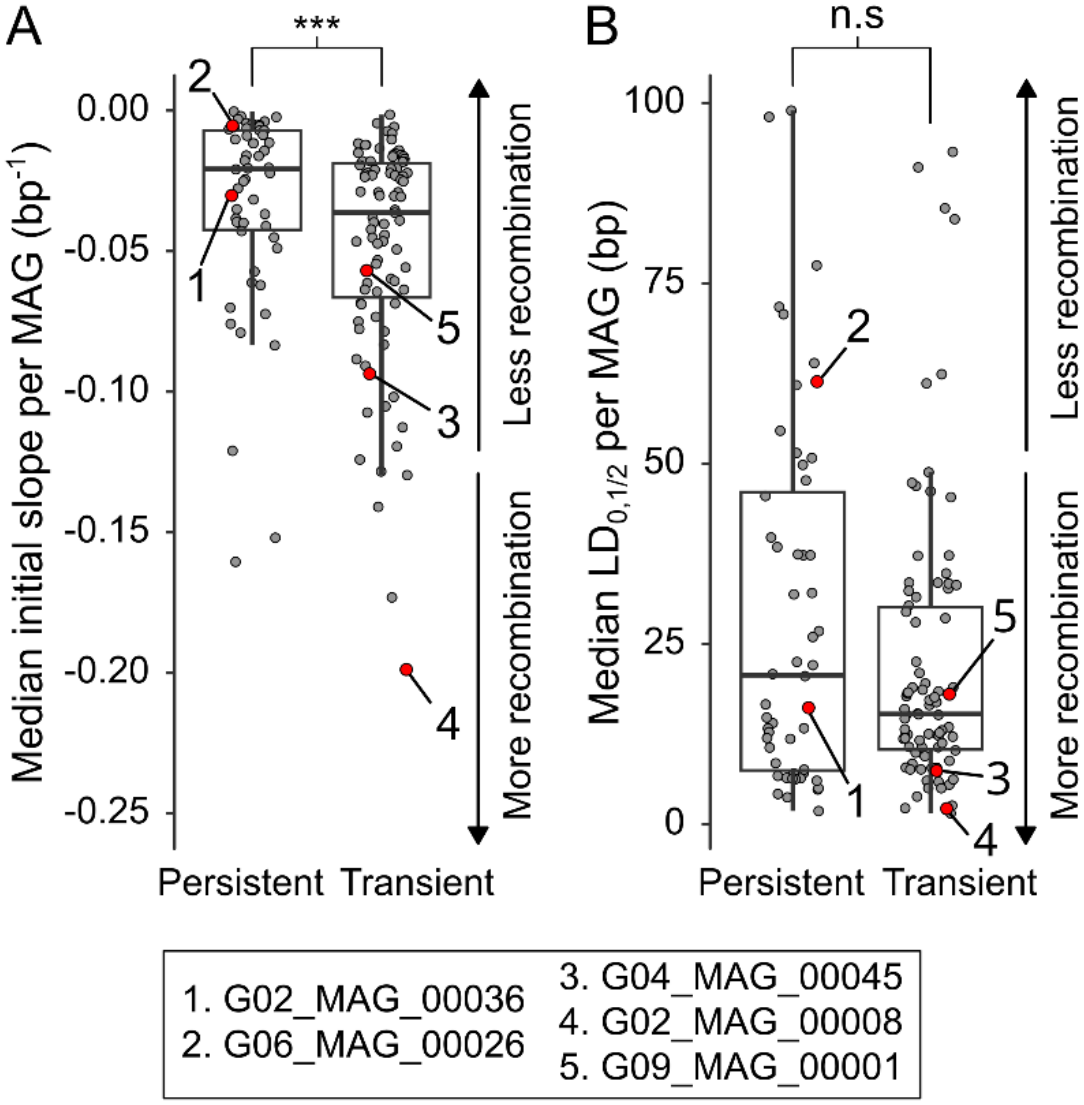
Estimated recombination levels of persistent and transient species. The recombination level was estimated by fitting an exponential function to the linkage disequilibrium (LD) decay. The LD metric used here was r^2^, as calculated by inStrain. Two estimates of the LD decay are shown here: the initial slope of the exponential (A) and the distance between SNVs (in base pairs) at which half of the initial decay is reached (see Supp. Fig. 8 for examples). For each MAG, the median of all samples for which an exponential could be fitted with an R^2^ > 0.5 is shown (outliers were removed in A).*** indicates significant differences (Kruskal-Wallis test, p-value < 0.001). Example MAGs developed in the main text are colored in red.

The LD decay was faster for the Flavobacteriaceae G02_MAG_00036 than for *Amylibacter* (G06_MAG_00026) at all time points, indicating an overall higher recombination rate (Fig. 6, Supp. Fig. 8). This invalidates the hypothesis of a lower recombination rate in the Flavobacteriaceae leading to whole-genome sweeps instead of gene-specific sweeps. Instead, we postulate that the lower recombination rate in *Amylibacter* led to the emergence of a myriad of independent haplotypes.

Since the Flavobacteriaceae G02_MAG_00036 displays two populations with opposite allele frequencies, with a pattern maintained over the duration of the time series, frequent recombination between the two populations is unlikely. The faster LD decay in G02_MAG_00036 as compared to G06_MAG_00026 thus probably reflects recombination within each of the populations.

Of note, the LD decay decreased during the spring for the Flavobacteriaceae (Supp. Fig. 8), as would be expected during a more clonal and rapid growth. Thus, our metrics reflect the recent history of recombination within a given species, rather than a fixed rate of recombination that would be a characteristic of the species.

### Microdiversity patterns reveal a seasonal adaptive tracking within persistent microbial species

Variations in the allelic composition of a population can be explained either by adaptation to selective pressures, by genetic drift or by migration (e.g. the incoming of new alleles). The highly repeatable nature of the cyclic variation in allele frequencies observed in the two focal species as well as in most persistent species strongly suggests that it was rather driven by adaptive selection (Bergland *et al*., 2014). Based on the environmental parameters measured at the sampling site, we therefore searched for potential drivers of the microdiversity patterns we observed.

For the persistent Flavobacteriaceae G02_MAG_00036, the environmental parameters with the most significant correlations to the median allele frequencies of clusters 2 and 4 (which show seasonal alternance) were the phosphate concentration (pearson correlation, R = -0.69 and p = 3.89×10^-12^ for cluster 2; R = 0.68 and p = 1.16×10^-11^ for cluster 4) and nitrate concentration (R = -0.67 and p = 1.46×10^-10^ for cluster 2; R = 0.65 and p = 8.13×10^-10^ for cluster 4). We then looked for the genes containing non-synonymous mutations in these 2 classes of alleles showing seasonal variations. Such mutations were found in 1312 genes out of 1638, showing that the differentiation between these two groups impacts most of the genes. The COG categories G-Carbohydrate metabolism and transport and M-Cell wall/membrane/envelope biogenesis were enriched in genes containing non-synonymous mutations. To further explore the divergence between these two populations, we focused on the alleles of each population showing the 10% highest median allele frequency, which are supposedly fixed within a population either because they initiated the divergence or because they were selected and increased in frequency within this population (Supp. Table 3). Among the genes containing such alleles in the spring-dominating population (cluster 2), we identified numerous genes involved in the degradation of complex polysaccharides or their residues, such as a fucose permease, a chitinase, and several N-acetyl-beta-hexosaminidases (putatively involved in chitin degradation). We also found a number of peptidases/proteases, many outer membrane proteins and genes involved in LPS or cell wall biosynthesis, as well as genes involved in the interaction with other organisms or defense (microcin C transport system, putative colicin receptors, HigB-like toxin) (Supp. Table 3). For the winter-dominating population (cluster 4), high-allele frequency non-synonymous substitutions were enriched in several genes involved in detoxification such as an arsenate reductase and its regulator, a fluoride ion exporter, a Copper homeostasis protein (CutC family), a tellurite resistance protein and a nitronate monooxygenase (Supp. Table 3). For both clusters, we also identified genes involved in response to oxidative stress, which might indicate differences in association with phytoplankton (Hünken *et al*., 2008; Wang *et al*., 2020).

This suggests that the seasonal dominance of the spring-dominating population could be due to the efficiency of specific carbon-assimilation pathways, to the fine-tuning of membrane properties and/or to the specificity of interactions with other organisms through membrane components, while the winter-dominating population might be more resistant to toxic pollutants. However, the high number and the diversity of genes showing different alleles between these two populations prevented us from isolating a specific driver of their divergence, rather pointing to an advanced stage of differentiation that encompasses many metabolic, structural and defensive pathways.

We also looked for factors that could explain the increasing dominance of the spring-dominating population over years, by detrending the time series. The best predictors of the 8-years trend for the spring-dominating population were the Δ^15^N, the abundance of nanoeukaryotes and the ammonium concentration, though the correlation was not very strong. Thus, it is possible that a change in the eukaryotic community composition and abundance might have favored this population over the winter-dominating one. We further looked for genes showing a linear increase of pN/pS over the time series, indicating the apparition of new non-synonymous mutations that could potentially reflect the ongoing adaptation of the spring-dominating population. Among the 112 genes with a significant linear increase, we found another fucose permease and one of the N-acetyl-beta-hexosaminidases, as well as other polysaccharide-degrading enzymes (a fucose dehydrogenase, a beta xylosidase, an altronate hydrolase involved in alginate degradation), but also genes putatively involved in iron transport or heme metabolism (Supp. Table 4).

While *Amylibacter* sp. (G06_MAG_00026) showed much less variation in allele frequency, a seasonal signal was still detectable based on F_ST_ and MAF at some SNV positions (Fig. 3, Supp. Fig. 4). The cyclicity of this signal strongly suggests that it represents an adaptation to seasonal environmental variations. To identify the potential drivers of this adaptation, we looked for genes showing seasonal variation in nucleotide diversity π, a decrease in π being a potential clue of recent selection. By detrending the time series to select only the seasonal component, we identified 860 genes out of 1885 that showed a significant seasonal signal (Ljung-Box test p-value < 0.01 and not on contig extremity, see Methods), with 200 showing a lower π in summer and 660 showing a lower π in winter. Among the 44 genes with the strongest seasonal signal in π, we found 7 genes involved in the uptake or assimilation of nitrogen (amino-acids, peptides and ammonium transporters, a glutamine synthase and the nitrogen response regulator Ntrx), 4 potentially involved in the response to starvation and the uptake of small carbon-containing compounds, and 5 involved in phosphorus transport and assimilation including the three subunits of the PstABC phosphate transporter, found on the same contig (Fig. 7, Supp. Table 5). Among the 44 selected genes, 39 showed a lower π in winter, revealing that the assimilation of these essential nutrients is under strong selective pressure at this season. To identify the potential nature of this selective pressure, we correlated the π seasonal signal of the *pstABC* genes with environmental parameters and the strongest correlation was obtained with temperature (Fig. 7; correlation for all 44 genes is shown in Supp. Fig. 10). Thus, it seems that low winter temperatures are imposing a selective pressure on phosphate uptake, selecting some specific variants of phosphate uptake genes that increase in frequency in winter. This selective pressure is relaxed in spring and summer, allowing for other variants to rise back in frequency (Fig. 7). It is possible that this is a more general pattern (Supp. Fig. 10), which would explain the slight genome-wise increase in π observed in spring and summer for this species.

**Figure 7.**
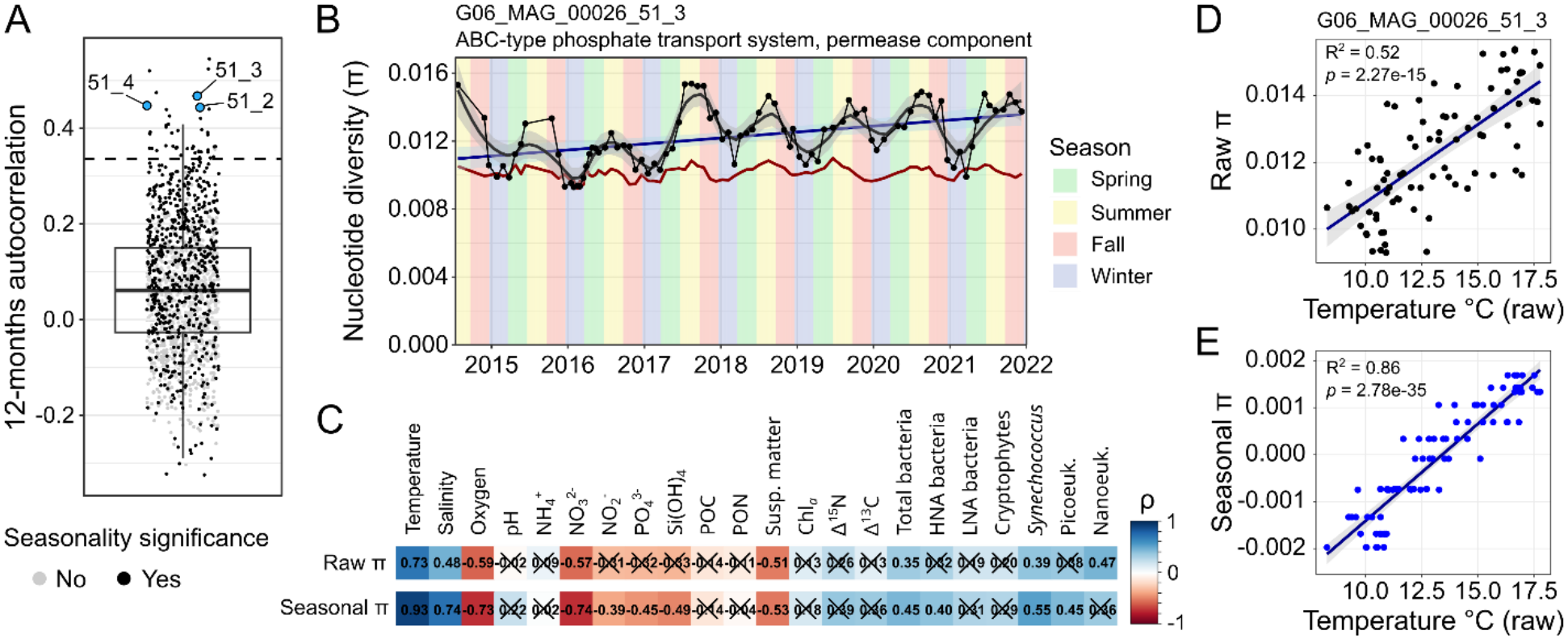
Selection of specific alleles of the phosphate transporter pstABC in winter in G06_MAG_00026 (Amylibacter sp.). A. Distribution of the 12-months autocorrelation of nucleotide diversity for genes not located on contig ends in G06_MAG_00026. The dashed horizontal line indicates the threshold used to select the genes with the strongest seasonal signal (mean + 2*sd). The pstABC genes are highlited. B. Nucleotide diversity profile for gene 51_3 (pstA). The red line shows the genome-wide nucleotide diversity average. The blue line shows the linear regression with a 95% confidence interval. C. Spearman rank correlation of nucleotide diversity to all available environmental parameters for gene 51_3 (pstA). The top row shows correlation of raw nucleotide diversity to raw values of environmental parameters, and the bottom row the correlation of the seasonal component of nucleotide diversity to raw values of environmental parameters. Correlations with p-values > 0.001 are crossed. (D, E) Raw nucleotide diversity (D) and seasonal component of nuleotide diversity (E) as a function of temperature. The black line shows the linear regression with a 95% confidence interval. Regression R^2^ and p-value are indicated on the graph. For other environmental parameters, see Supp. Fig. 9.

### Transient bacteria show drastic microdiversity changes over time

Population genetics theory predicts that in smaller populations, selection will be less efficient, but also that new alleles will be fixed or lost more rapidly. Because they stay below the detection level most of the year, transient species harbor relatively smaller population sizes except when they peak in abundance (Fig. 1) and hence experience frequent bottlenecks. While by definition they cannot show a seasonal rhythm in allelic composition as observed in persistent species, pluriannual patterns can be investigated. We first analyzed the dynamics of allele frequency in two of the 74 transient species showing a significant linear increase of F_ST_ with time (linear regression, p-value < 0.01, Fig. 8), indicative either of a progressive genetic drift or of a selection of some alleles. G04_MAG_00045 belongs to the Opitutales order (class Verrucomicrobiae) and was detected only during the spring phytoplankton bloom and to a lesser extent in summer (Fig. 8). G09_MAG_00001 is a Puniceispirillales species (class Alphaproteobacteria), which was detected only in fall and winter and had one of the lowest genome-wide nucleotide diversity in the whole dataset (Fig. 8, Supp. Fig. 3). In G04_MAG_00045, no clear structure was detectable when grouping alleles based on the distribution of their allele frequency over time (Supp. Fig. 11), indicative of either a mix of many haplotypes or a pervasive recombination. Our measure of LD decay indicated a rather high level of recombination (Fig. 6). When looking for SNV positions with a linear variation in allele frequency, the vast majority (34580, 95.3%) showed no significant change, and we found as many SNVs with a significantly increasing (894, 2.5%) and decreasing (804, 2.2%) MAF, including SNVs that got fixed during the time series (137; 52 non-synonymous, 72 synonymous, 1 ambiguous and 12 outside genes) and SNVs where a new allele appeared and increased rapidly in frequency (54 ; 15 non-synonymous, 32 synonymous, 7 outside genes). This pattern could suggest that the linear change of F_ST_ was mostly due to genetic drift, with a few adaptive alleles rising in frequency in the population through recombination.

**Figure 8.**
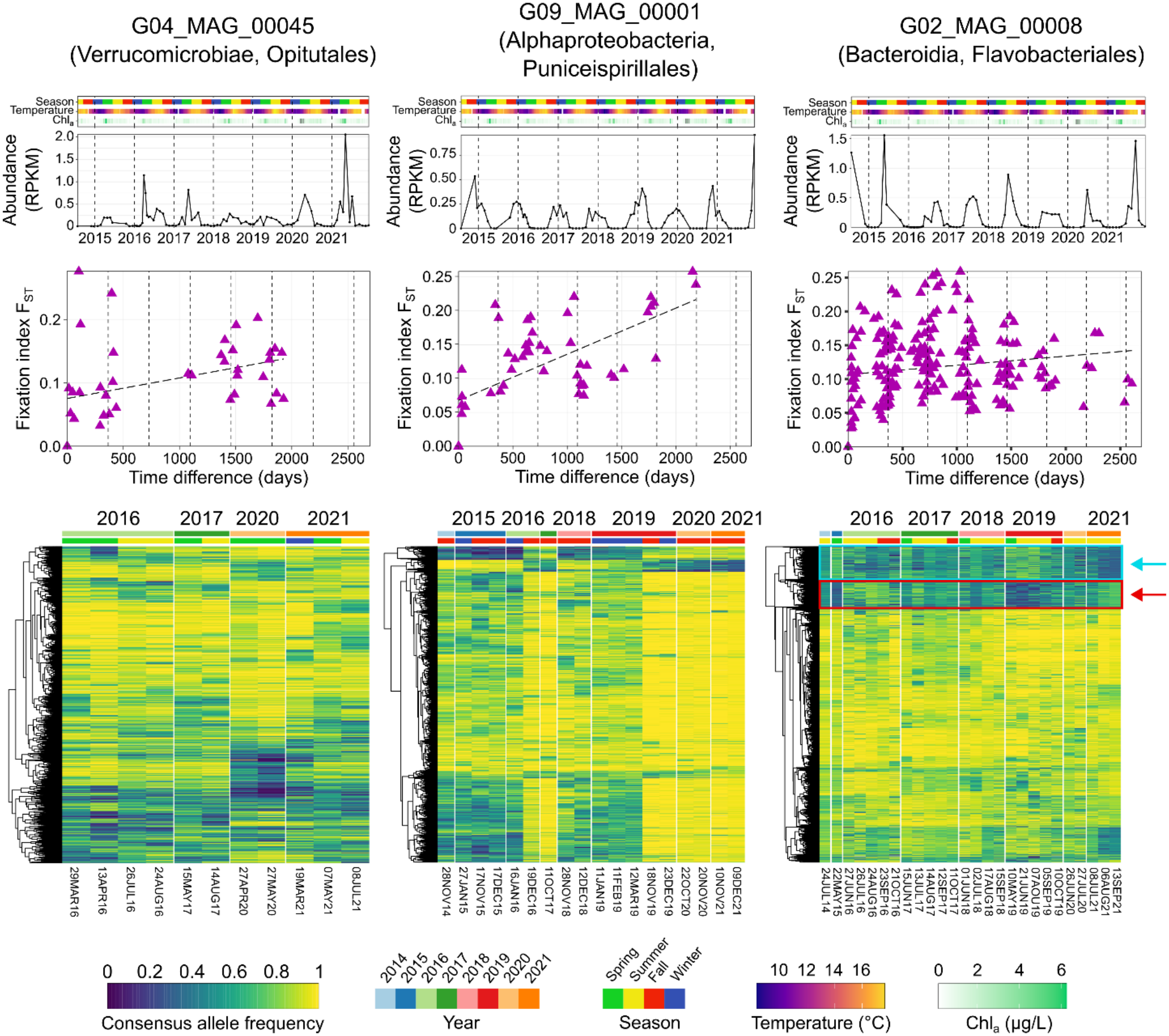
Microdiversity patterns of three transient bacteria. Top row shows the relative abundance profile (RPKM), middle row shows the fixation index F_ST_ as a function of time difference, with the dotted line representing the linear regression, and bottom row shows a heatmap of the popular consensus allele frequency through time for 5000 random SNV positions. The popular consensus allele at a given SNV position is the most frequently observed allele at that position. For G02_MAG_00008, the clusters of SNVs with cyclic allele frequency variation are highlighted.

In contrast, most alleles in G09_MAG_0001 present in 2014 were either fixed or disappeared in 2019 (Fig. 8 and Supp. Fig. 11), resulting in 30% of SNV positions showing a significant linear increase in MAF and only 2.1% showing a significant linear decrease, while 66.4% showed no significant linear change. This pattern is indicative of a whole genome sweep, where selection at one or a low number of loci drives the fixation of a whole genotype due to strong genetic linkage. Our measure of LD decay indicated an intermediate level of recombination (Fig. 6), but it includes only the few samples with enough linked SNVs to reliably measure it.

Finally, we analyzed the variation of allele frequencies in a species showing non-linear variations in F_ST_ across time (linear model p-value=0.019). G02_MAG_0008 is a Crocinitomicaceae that is detected from late spring to early fall. Its genome-wide nucleotide diversity is rather low, with particularly low values in 2019 as compared to other years. This pattern is driven by a small proportion of SNVs, which have intermediate but variable allele frequencies, with some alleles increasing in frequency in 2019 (highlighted on Fig. 8). This suggests an alternating selection over multiple years, which could potentially be driven by biotic interactions, such as specificity in the resistance to a predator or on the contrary in the infection of a specific prey. Among the genes containing non-synonymous variants following this multi-year pattern (cluster 1 in Supp. Fig. 11c), many are indeed potentially involved in cell-cell interactions: antimicrobial synthesis genes (latarcin, polyketide synthesis, or a gene putatively involved in the synthesis of 4-hydroxybenzoate), cell-wall modification enzymes (e.g. G02_MAG_00008_3_37, containing PFAM PF03706, putatively adding lysyl groups to membrane lipids to counteract attack by membrane-damaging external cationic antimicrobial molecules), secretion systems (type IX), as well as many external proteins. This group of genes also includes a putative autotransporter adhesin and a predicted opacity protein, which are known for their role in cell adhesion (Dehio *et al*., 1998; Linke *et al*., 2006), and genes involved in the uptake of heme iron also found in phytoplankton-associated bacteria (Hogle *et al*., 2017) suggesting that G02_MAG_0008 might be an algicidal bacterium (Supp. Table 6).

These examples reveal the contrasted patterns of microevolution that can result in a change of allelic composition in transient coastal bacteria.

## Discussion

### Difference in the level of intraspecific diversity between persistents and transients

Our analysis of an 8-year time series shows great variability between species at the intraspecific diversity level, in particular between species able to persist over seasonal cycles and those that are only present episodically. Persistent species show a higher diversity, and each could be seen as a community of genotypes: the seasonal variations in allele frequencies mirror the seasonal variations in community composition at the species level. Such a seasonality within species was also recently observed over 20 years in lakes (Rohwer *et al*., 2025).

What are the drivers of this seasonality? The highly repeatable pattern and the analysis of our focal species indicate a strong direct or indirect impact of physico-chemical parameters, notably the water temperature. In contrast, pluriannual trends in the change of allelic frequency could be driven by biotic interactions, such as viral infections or phytoplankton infection (e.g. the transient Crocinitomicaceae G02_MAG_0008), or trophic interactions (e.g. a change in microeukaryotes communities that influences the availability of specific organic compounds used by the persistent Flavobacteriaceae G02_MAG_00036). Previous work similarly identified ecological differentiation of very closely related *Roseobacter sp.* isolates, with specific alleles likely driving association to different phytoplankton hosts (Wang *et al*., 2020). Another study also identified gene variants with seasonal variations in frequency within coastal Flavobacteriaceae in the Gulf of Maine, without pointing to specific environmental drivers (Tully *et al*., 2014). Variations in gene content between temporally co-occurring species were also suggested to drive ecological differentiation, such as genes involved in iron transport, cell attachment, and polymer degradation in coastal Flavobacteriaceae (Tully *et al*., 2014) or the use of carbohydrates and copper in bloom-associated *Rhodobacteraceae* (Nowinski *et al*., 2023). Such variations in gene content between subspecies populations were not accessible with our pipeline, which might explain our difficulty to identify the drivers of seasonality and long-term trends, in particular for G02_MAG_0036.

Aside from this seasonality, the high level of intraspecific diversity of persistent species indicates that they don’t evolve by a succession of hard whole genome sweeps where a new, highly adapted variant sweeps through the population, purging the existent diversity, as is observed in long-term experimental evolution in constant culture conditions with no genetic exchange (Maddamsetti *et al*., 2015; Lenski, 2017). The factors maintaining such genetic diversity within a species is a highly debated topics in evolution (Barrett and Schluter, 2008). Among these factors, a role of environmental fluctuations in maintaining genetic diversity was proposed long ago (Dempster, 1955), though initial theoretical models with stochastic fluctuations in selection did not fully support it (Yamamichi *et al*., 2023). It was recently proposed that periodic fluctuations, such as the seasonal variations of our coastal ecosystem, may be more efficient in maintaining genetic diversity than stochastic ones (Yamamichi *et al*., 2023). However, previous studies of bacterial microdiversity in the open ocean yielded inconsistent results. By comparing two sites with different seasonality, one in the Atlantic Ocean (BATS, higher seasonality) and one in the Pacific Ocean (HOT, lower seasonality), Kashtan *et al*. observed a higher diversity of *Prochlorococcus* in the low-seasonality Pacific site, and argued that this could be due either to the high Atlantic seasonality reducing the diversity, or to major differences in population sizes between the sites (Kashtan *et al*., 2017). In the same sites, Hwang *et al*. observed the opposite pattern for other species, with a higher diversity in the high-seasonality Atlantic site (Hwang and Girguis, 2022). Our work brings strong additional evidence in favor of a role of periodically fluctuating selection in the maintenance of genetic variation in natural populations of haploid, asexual organisms, which adds to observations from experimental evolution of bacteria (Rozen *et al*., 2009; Yi and Dean, 2013) and observations in eukaryotes (Bergland *et al*., 2014; Schaffner *et al*., 2019; Rudman *et al*., 2022). The change in the direction of selection seems to favor different alleles depending on the season, creating adaptive oscillations that prevent allele fixation and the associated sweeps of diversity (Rudman *et al*., 2022; Yamamichi *et al*., 2023).

If genetic diversity can be maintained by environmental fluctuation, the diversity also creates a basis to survive fluctuations. The analysis of the composition of intraspecific diversity in persistent species shows that it is largely dominated by rare variants. Most of these rare variants are likely neutral (as indicated by the overall low pN/pS) and rapidly lost by genetic drift, and some could be deleterious and in the process of being eliminated by purifying selection. Nevertheless, these variants represent a standing genetic variation that could become beneficial, should some changes in environmental conditions occur (Barrett and Schluter, 2008). Such standing variation is known to accelerate evolution as compared to *de novo* evolution by the apparition of new mutations (Hermisson and Pennings, 2005; Barrett and Schluter, 2008). Together with a sufficient population size, standing variation is also necessary to allow for evolutionary rescue and avoid extinction in case of a strong perturbation (Bell, 2017).

In contrast, transient species show a lower intraspecific diversity. A lower micodiversity level of transient species was previously described in freshwater bacteria (Meziti *et al*., 2019; Okazaki *et al*., 2022) and in coastal giant viruses (Fang *et al*., 2024), and hypothesized to be linked to smaller effective population sizes. Our observation that transient species display a higher proportion of non-synonymous variants, indicating a weaker effect of purifying selection, strongly supports this hypothesis of smaller effective population sizes. This can be linked to their population dynamics, their strong annual decrease in population census size inducing strong bottlenecks. Accordingly, we observed more drastic changes in allele frequencies and a faster fixation of alleles in these transient species. Because of their dynamics, these transient species are forced to recreate diversity de novo every year. They display a smaller pool of alleles from which they could adapt, and their shorter growth period gives them less opportunity to generate new diversity.

As a result, one could expect the transient species to be more susceptible to environmental perturbations, and at higher risk of extinction. In a sense, the more diverse persistent species are more resilient and stable, which resonates with the diversity-stability debate in ecology (McCann, 2000).

### The roles of recombination and adaptation in structuring microdiversity

What are the mechanisms structuring intraspecific microdiversity? In some species, such as G06_MAG_00026 and G04_MAG_00045, we observed no clear structure in subpopulations. Such a pattern can be explained either by a high recombination (homogenizing the population) or by the coexistence of a myriad of independent lineages slowly diverging (Kashtan *et al*., 2017; Hoetzinger *et al*., 2024). The relatively low recombination level estimated for G06_MAG_00026 (*Amylibacter sp.*) suggests that its microdiversity consists in rather clonal, co-occurring genotypes, which would be in line with the reported observation of closely related co-occurring subspecies with a clonal structure in another member of the Paracoccaceae family (*Roseobacter sp.*) (Wang *et al*., 2020). In the transient G04_MAG_00045 the absence of microdiversity structure might in contrast be due to a relatively high recombination level. These two possibilities remain hard to discriminate because recombination is difficult to measure (Chan *et al*., 2006; Oliveira *et al*., 2016; Simpson *et al*., 2025), and short-read metagenomics prevents the reconstruction of genotypes. In the future, other sequencing methods that preserve linkage information (e.g. long-read and HiC sequencing) should help in measuring recombination and maybe follow individual genotypes through time (Simpson *et al*., 2025; Shaw *et al*., 2026). Overall, our measures of recombination seem to indicate that recombination is usually quite high, as we often observed a decay in linkage disequilibrium over a few hundreds of bases. Nevertheless, some species such as G02_MAG_00036 show a clear structure in subpopulations. G02_MAG_00036 has two populations (each presenting microdiversity with intrapopulation recombination), which seem to be isolated from each other by a barrier to recombination. While the nature of this barrier remains to be determined, it clearly indicates ongoing speciation. The fact that each of these two populations presents microdiversity could be due to i) an ancient barrier to recombination allowing each population to diversify, ii) the maintenance of polymorphism through speciation (incomplete lineage sorting) (Abby and Daubin, 2007; Degnan and Rosenberg, 2009; Grébert *et al*., 2022) or iii) the parallel, allopatric evolution of the two populations before they got mixed at our sampling site. Whether both populations will be maintained as separate species remains to be seen in years to come, as the spring-dominating population seems to slowly overcome the winter-dominating one.

Our results reveal that the evolution of at least some persistent bacteria follows the model of adaptive tracking with antagonistic pleiotropy (Song *et al*., 2025), a special form of fluctuating selection (Bell, 2010). It is likely a frequent mode of evolution for coastal bacteria at temperate latitudes, where seasonality is strong. In this mode of evolution, adaptation occurs continuously through the increase in frequency of beneficial alleles, but beneficial mutations are environment-specific and become deleterious or neutral when the environment changes (i.e. antagonistic pleiotropy). As environmental change is too frequent to allow for the fixation of beneficial alleles, the population endlessly tracks the environment, always lagging somewhat behind (Bell, 2010). Our work is one of the rare descriptions of such a mode of evolution in nature (Rudman *et al*., 2022), but such evolution is likely to be very frequent in microbes, who have short generation times. Our results reveal that demography (population size and dynamics) is probably a key parameter determining if adaptive tracking can occur: transient species, which face strong bottlenecks, do not seem to experience it. An interesting consequence of adaptive tracking is that populations are maladapted each time the environment changes (Song *et al*., 2025). Brennan and Logares (Brennan and Logares, 2022) recently asked whether the marine microbiome reflects current or past environmental conditions at the intraspecific level. The rapid adaptation observed here suggests that intraspecific diversity reflects *recent* environmental conditions – though not necessarily the *current* ones, after which the population is running to adapt. Such maladaptation to new conditions could have an impact on community successions, for example if it leads to an uncomplete degradation of organic matter at the onset of the bloom, benefiting bacteria at a later stage of succession.

### Can the future evolution of marine bacteria be predicted?

A fundamental question in evolution is whether evolution is a deterministic (and predictable) or stochastic process (Blount *et al*., 2018). Experimental evolution has demonstrated that in simplified environments, a significant part of evolution is deterministic, as evidenced by the parallel evolution observed between replicates (Cooper *et al*., 2003; Woods *et al*., 2006; Rudman *et al*., 2022), but that some evolutionary events are unpredictable in particular due to the impact of historical contingency on evolutionary outcomes (Blount *et al*., 2008). The cyclical, repeatable changes in allele frequency we observed in persistent species demonstrate that a great part of evolution can be seen as deterministic in the much more complex coastal communities. In contrast, the evolution of transient species might be more stochastic, and the difference between the two categories is likely due to differences in minimum population size.

Our results are thus of paramount importance to model the response of marine microbial communities to short and long-term environmental variations and to predict their composition in projections of the future global ocean. The fast adaptive tracking of persistent species means that evolution by adaptation must be considered when modelling the future of our ocean. However, this adaptation cannot be modelled in the same way for all microbes, since their evolutionary dynamics depend on their ecological strategy.

## Acknowledgements

The authors acknowledge the Pôle de Calcul et de Données Marines (PCDM, http://www.ifremer.fr/pcdm) for providing DATARMOR storage, data access, computational resources, visualization and support services. They also thank the SOMLIT program coordinated by CNRS-INSU and the Research Infrastructure ILICO in providing the environmental parameters, and particularly the SOMLIT-Portzic team, Emilie Grossteffan, Jérémy Devesa and Peggy Rimmelin-Maury for their help during the sampling.

## Data availability statement

Raw reads of the MicroBrest time-series metagenomes were submitted in the European Nucleotide Archive under the study/project number PRJEB32650. Other samples from the Iroise sea used for co-assembly were submitted in another study/project PRJEB32620. All details regarding samples and submitted metagenomes are given in Supp. table 1. In addition, the Anvi’o contig.db gathering information (i.e. nucleotide sequences, number of contigs, all functional annotations) of all the MAGs within the MicroBrest collection is available at the following link: 10.5281/zenodo.23492034. All code will be made available upon publication.

## Authorship

HD and LM designed the study. CL, CP and LM set up the MicroBrest time-series. CL and MP carried out field and laboratory work. HD, CL and JA performed bioinformatic and statistical analyses. HD and LM contributed to data interpretation. HD wrote the manuscript with substantial input from all the authors.

