## Supplemental Figures for "Eco-evolutionary trajectories of marine bacteria under seasonal environmental fluctuations"

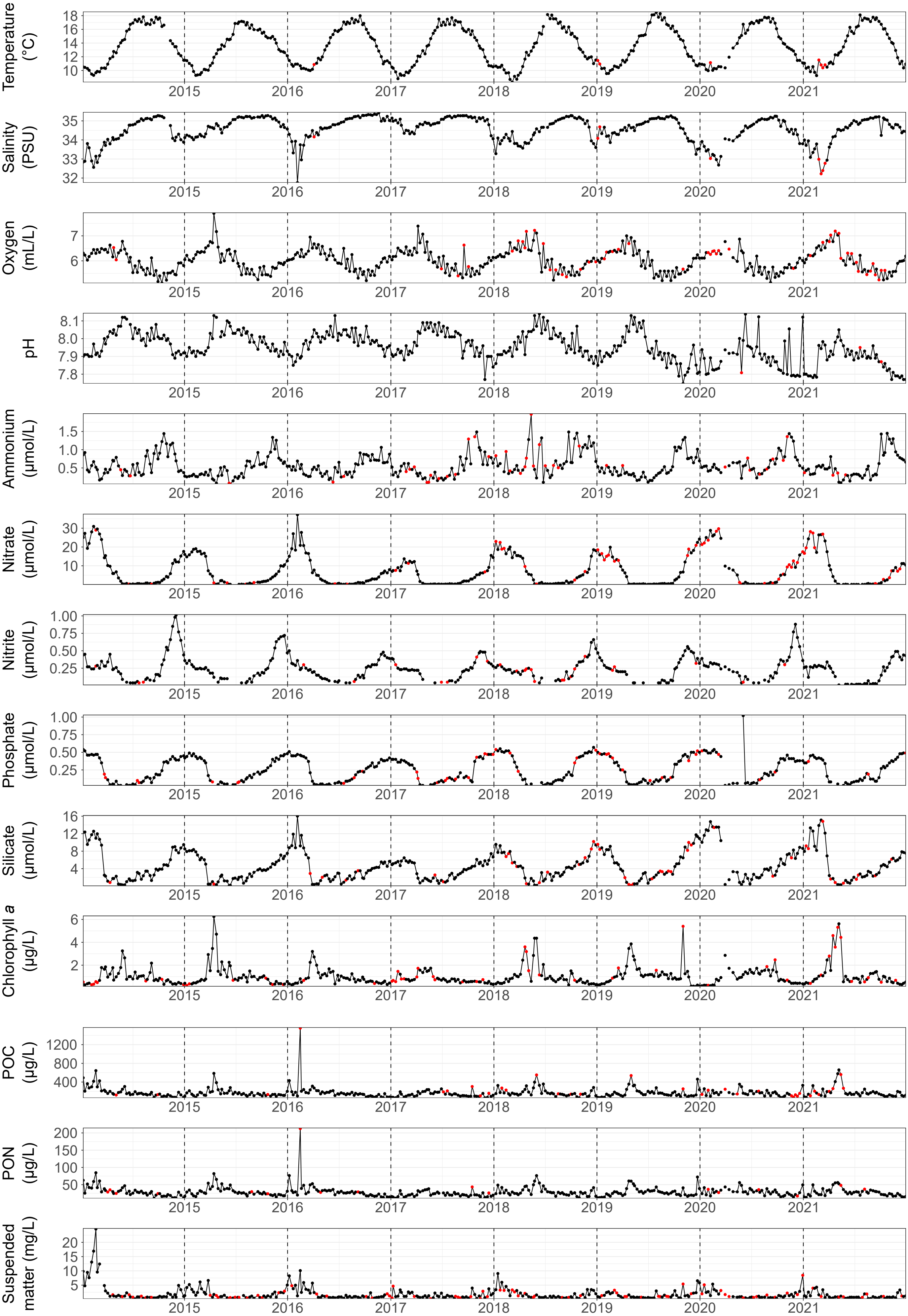

Temperature (°C)
18
16
14
12
10
2015 2016 2017 2018 2019 2020 2021
Salinity (PSU)
35
34
33
32
2015 2016 2017 2018 2019 2020 2021
Oxygen (mL/L)
7
6
2015 2016 2017 2018 2019 2020 2021
pH
8.1
8.0
7.9
7.8
2015 2016 2017 2018 2019 2020 2021
Ammonium (µmol/L)
1.5
1.0
0.5
2015 2016 2017 2018 2019 2020 2021
Nitrate (µmol/L)
30
20
10
2015 2016 2017 2018 2019 2020 2021
Nitrite (µmol/L)
1.00
0.75
0.50
0.25
2015 2016 2017 2018 2019 2020 2021
Phosphate (µmol/L)
1.00
0.75
0.50
0.25
2015 2016 2017 2018 2019 2020 2021
Silicate (µmol/L)
16
12
8
4
2015 2016 2017 2018 2019 2020 2021
Chlorophyll *a* (µg/L)
6
4
2
2015 2016 2017 2018 2019 2020 2021
POC (µg/L)
1200
800
400
2015 2016 2017 2018 2019 2020 2021
PON (µg/L)
200
150
100
50
2015 2016 2017 2018 2019 2020 2021
Suspended matter (mg/L)
20
15
10
5
2015 2016 2017 2018 2019 2020 2021

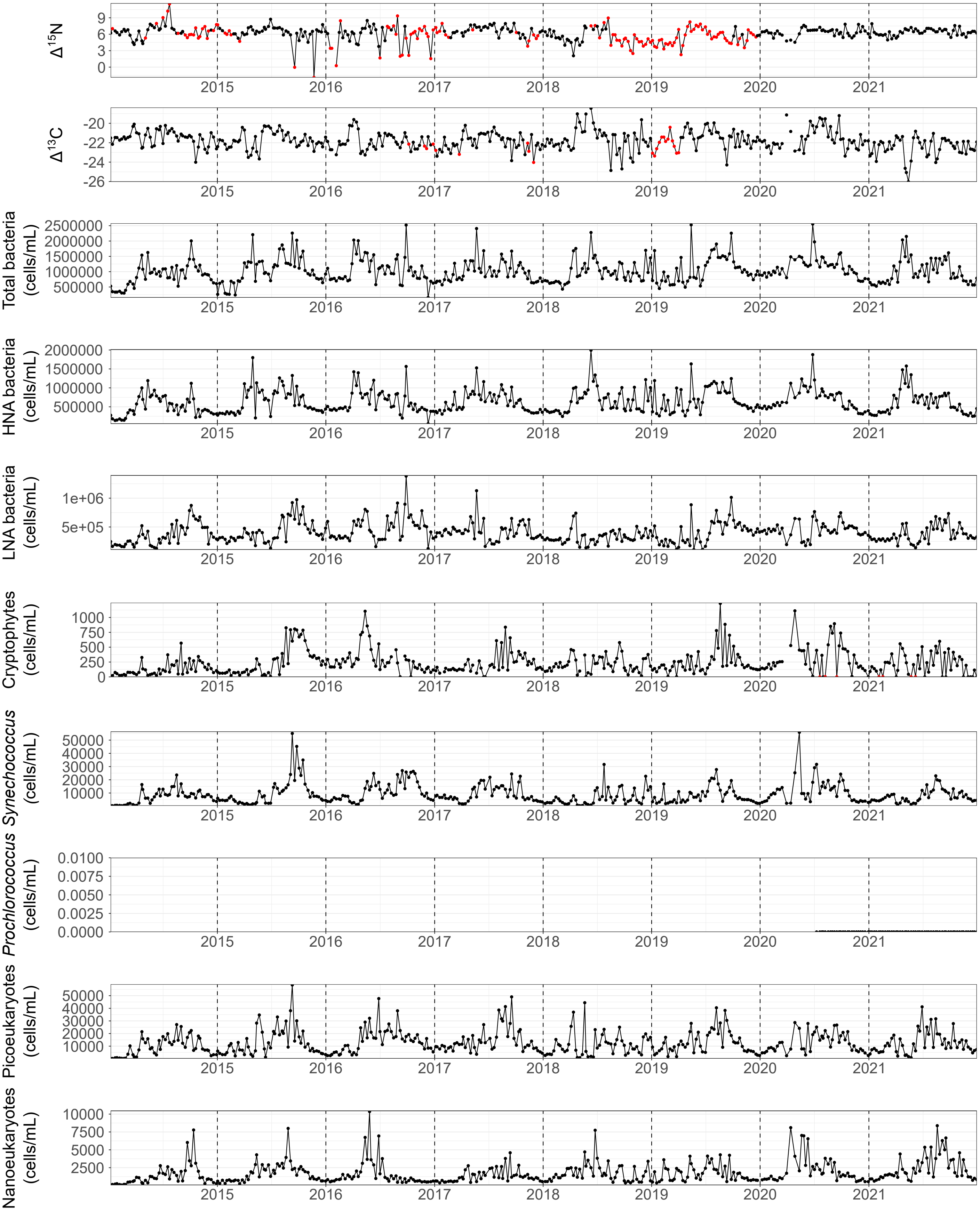



**Supplemental Figure 1**: Variation of the 13 contextual parameters measured by the SOMLIT service between January 2014 and December 2021. Data was retrieved from the SOMLIT data portal https://www.somlit.fr/ and is also available at https://doi.org/10.17882/91173. Red dots indicate points with a quality code of 3, which flags questionable measurements that were nevertheless kept in our analyses. Black dots indicate good-quality measurements. POC: Particulate Organic Carbon. PON: Particulate Organic Nitrogen. HNA: High Nucleic Acid. LNA: Low Nucleic Acid.

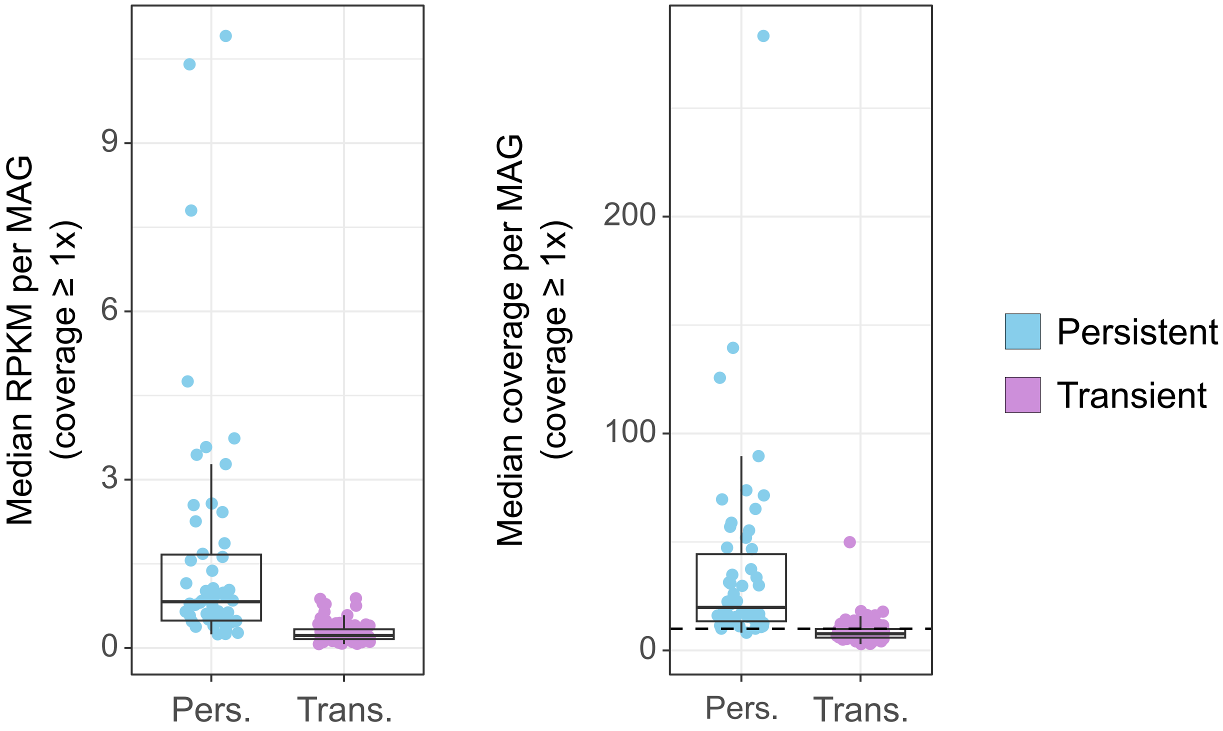


**Supplemental Figure 2**: Comparison of relative abundance and coverage between persistent and transient species. This is the same data as Figure 1, but showing all MAGs, including outliers with high coverage. Median RPKM (left) and median coverage (right) are shown for each MAG. To ensure a fair comparison between transient and persistent MAGs, the median was computed by only considering samples where the MAG's detection was above 20% and the coverage above 1x.

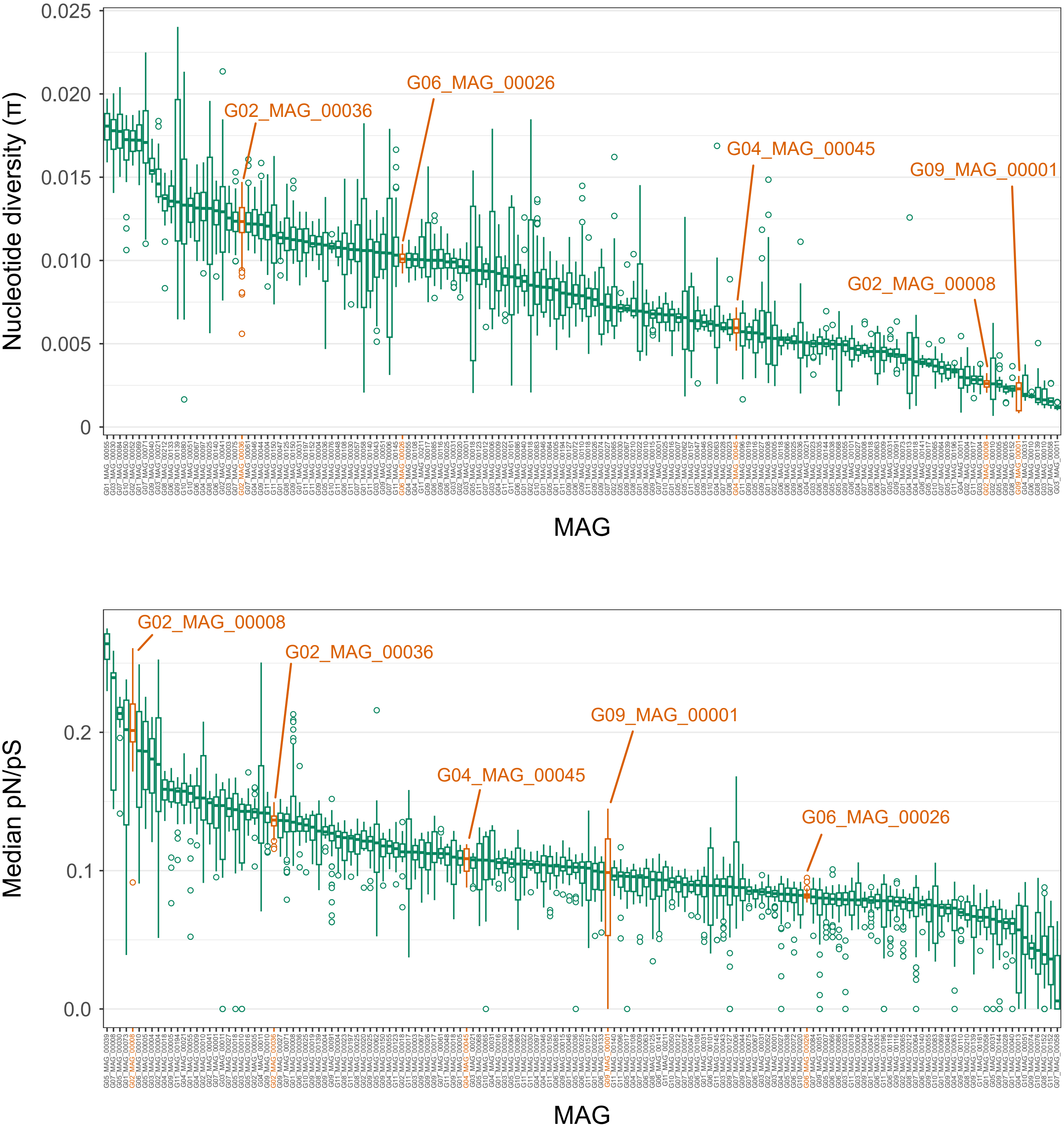


**Supplemental Figure 3**: Distribution of nucleotide diversity and pN/pS for each MAG. A. Distribution of per-sample, genome-wide nucleotide diversity for each MAG. MAGs are ordered by decreasing median nucleotide diversiry. B. Distribution of per-sample median of gene-level pN/pS for each MAG. MAGs are ordered by decreasing median of all samples. MAGs taken as examples in the text are highlighted in orange.

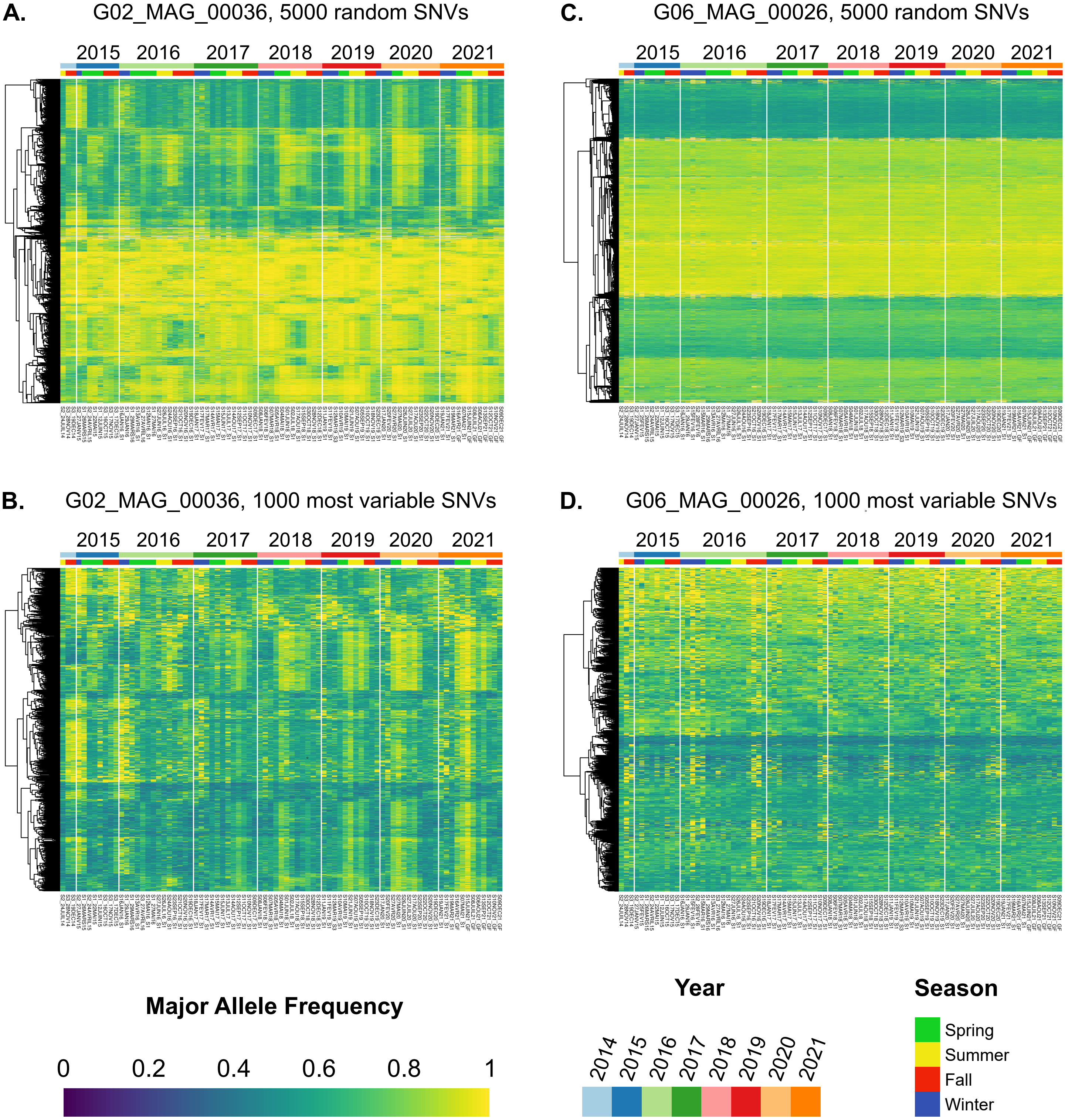


**Supplemental Figure S4**: Major allele frequency (MAF) variations accross the time series for G02_MAG_00036 and G06_MAG_00026. A. MAF variations for 5000 randomly chosen SNVs out of 63910 fo G02_MAG_00036. B. MAF variations for the 1000 SNVs showing the highest coefficient of variation in MAF for G02_MAG_00036. C. MAF variations for 5000 randomly chosen SNVs out of 40048 fo G06_MAG_00026. D. MAF variations for the 1000 SNVs showing the highest coefficient of variation in MAF for G06_MAG_00026. For all heatmaps, samples and SNVs showing too many undetermined allele frequency were removed prior to SNV selection.

### Correlation distance (Spearman)

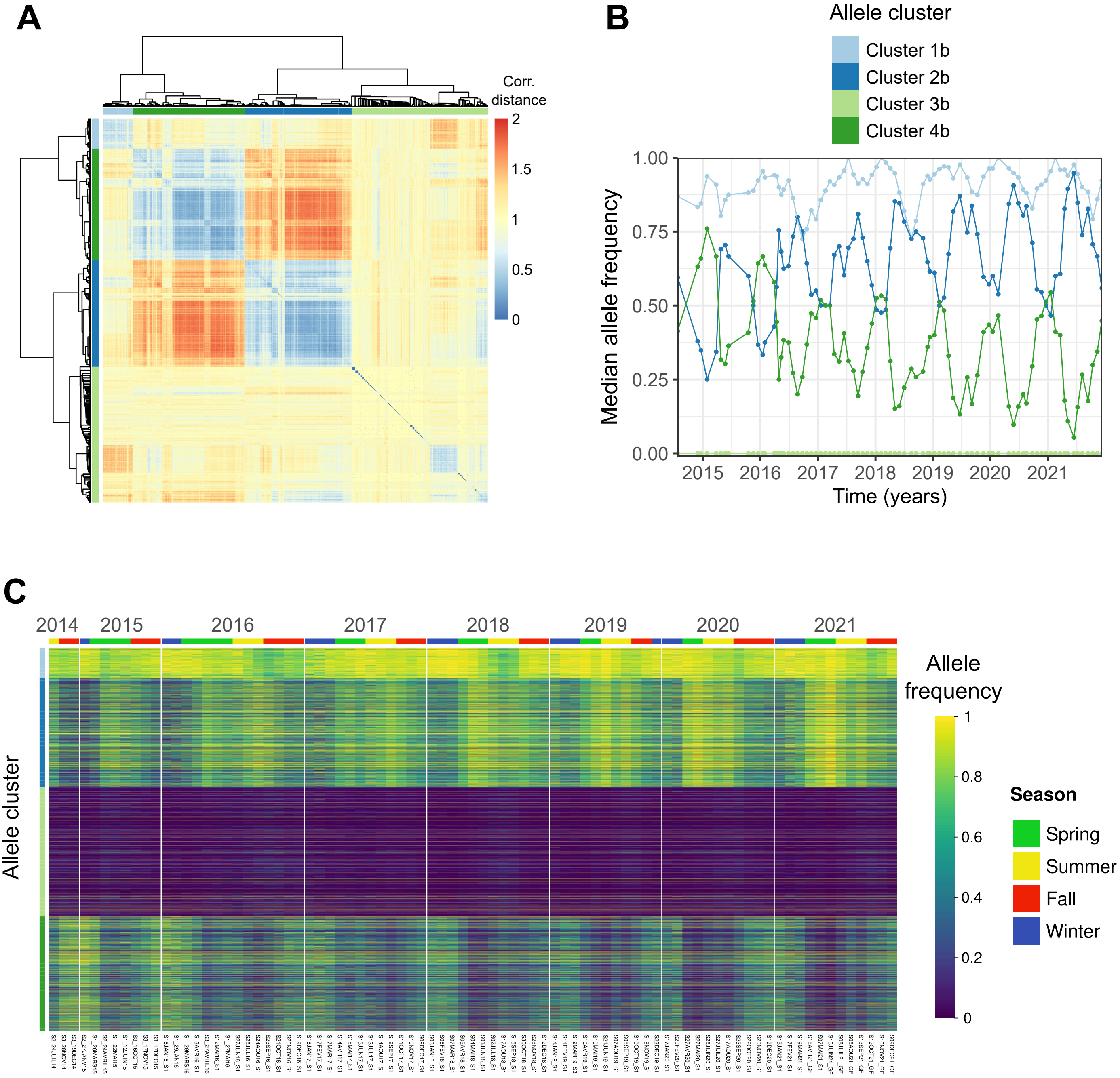



**Supplemental Figure S5**: Classification of alleles for G02_MAG_00036 based on correlation distance. Individual alleles were clustered based on their allele frequency profile using correlation distance (1 - Spearman's Rho). A. Heatmap of correlation distance showing the 4 clusters of alleles. Each row and each column represent an allele at a variable position in the genome (there are multiple alleles for each variable position). For computational reasons, the heatmap shows random 31420 alleles out of the 157099 alleles detected (20%). B. Variation of the median allele frequency for each of the 4 clusters of alleles across the time series. C. Heatmap of allele frequency across time. All alleles are shown, grouped by cluster as indicated on the left. The top row depicts seasons.

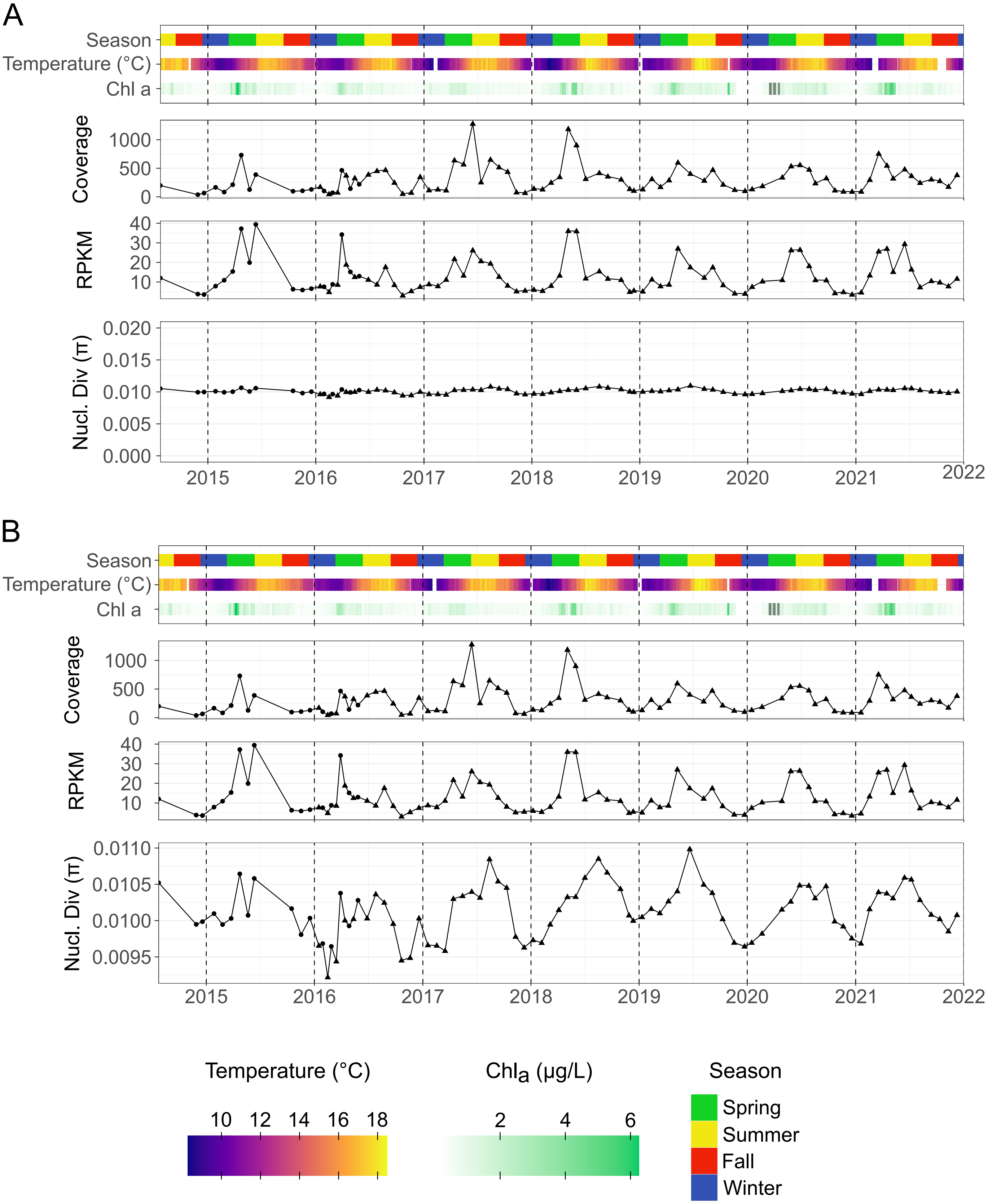


**Supplementary Figure S6**: Variation of nucleotide diversity in G06_MAG_00026 (*Amylibacter* sp.). Panels (A) and (B) use different scales for nucleotide diversity (π). Each panel shows the variations of key parameters (temperature and chlorophyll *a*), coverage, relative abundance expressed as RPKM (reads per kbp per Mb) and π. In (A), the scale used for the y axis corresponds to the range of π observed in the dataset when considering all species while the scale used in (B) allows to see the slight variations of π between seasons.

### Correlation distance (Spearman)

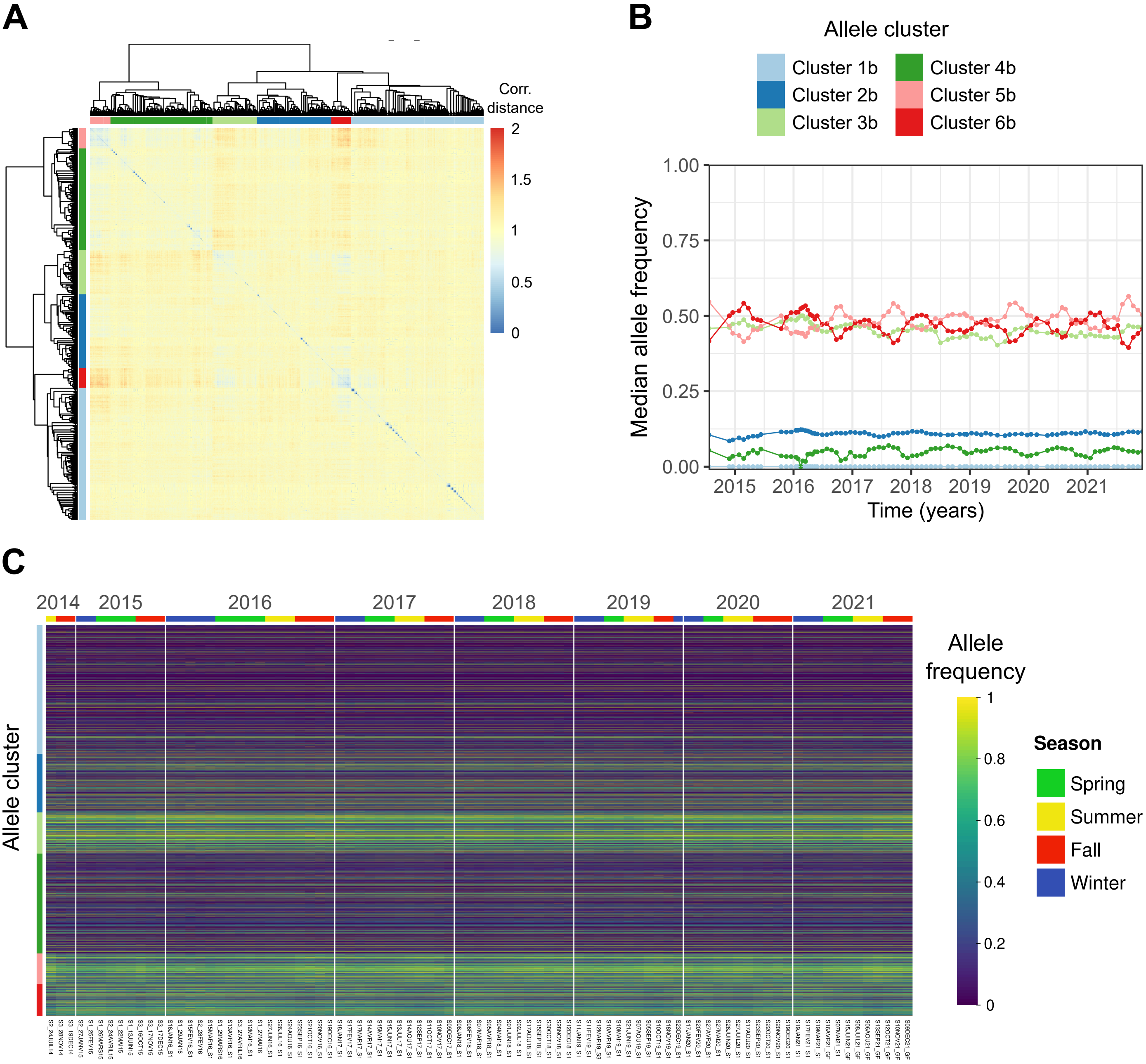


**Supplemental Figure S7b**: Classification of alleles for G06_MAG_00026. Individual alleles were clustered based on their allele frequency profile using correlation distance (1 - Spearman's Rho). A. Heatmap of correlation distance showing the 6 clusters of alleles. Each row and each column represent an allele at a variable position in the genome (there are multiple alleles for each variable position). For computational reasons, the heatmap shows random 26635 alleles out of the 133173 alleles detected (20%). B. Variation of the median allele frequency for each of the 6 clusters of alleles across the time series. C. Heatmap of allele frequency across time. All alleles are shown, grouped by cluster as indicated on the left. The top row depicts seasons.

### Euclidean distance

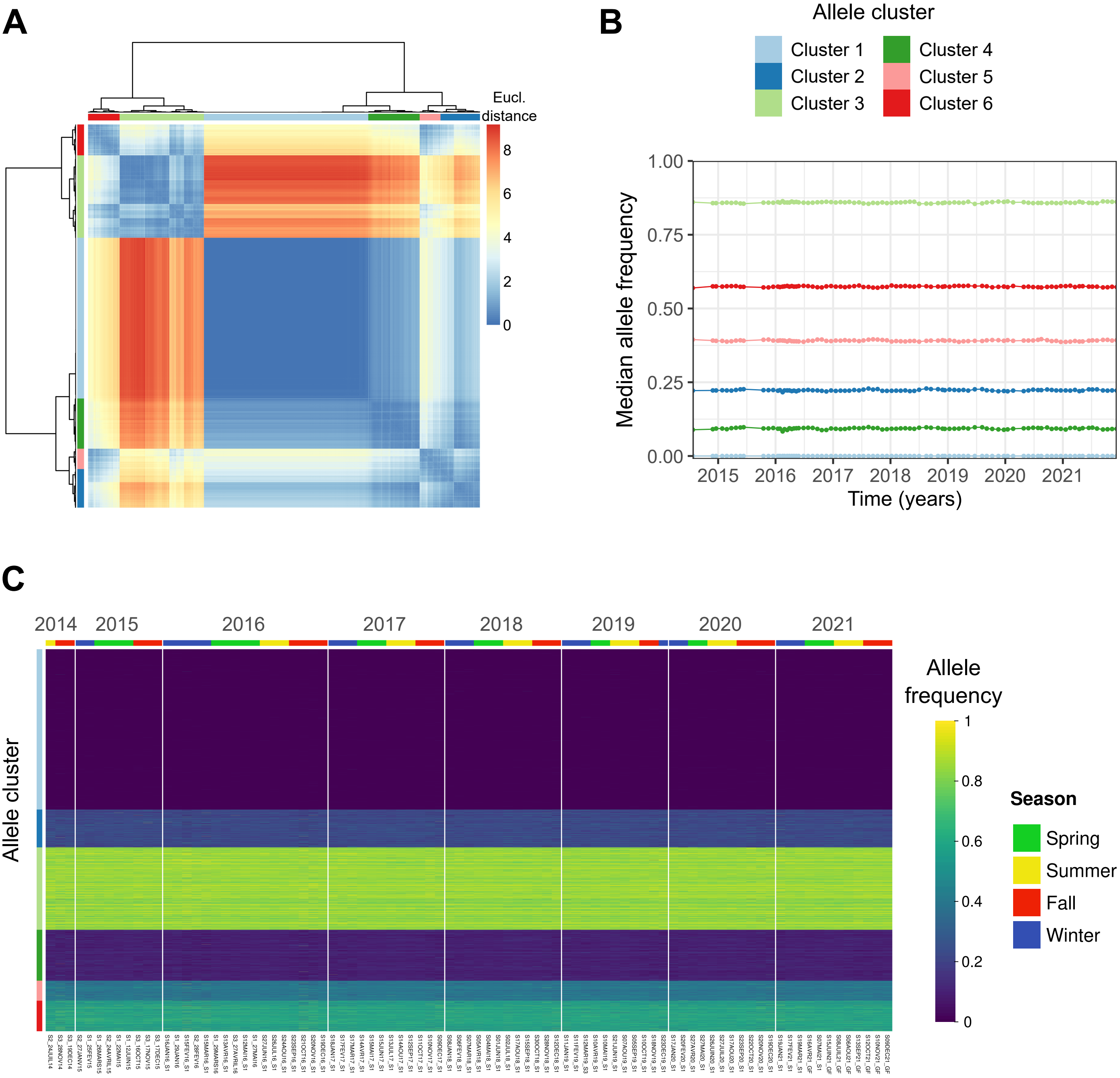


**Supplemental Figure S7a**: Classification of alleles for G06_MAG_00026. Individual alleles were clustered based on their allele frequency profile using Euclidean distance. A. Heatmap of Euclidean distance showing the 6 clusters of alleles. Each row and each column represent an allele at a variable position in the genome (there are multiple alleles for each variable position). For computational reasons, the heatmap shows random 26635 alleles out of the 133173 alleles detected (20%). B. Variation of the median allele frequency for each of the 6 clusters of alleles across the time series. C. Heatmap of allele frequency across time. All alleles are shown, grouped by cluster as indicated on the left. The top row depicts seasons.

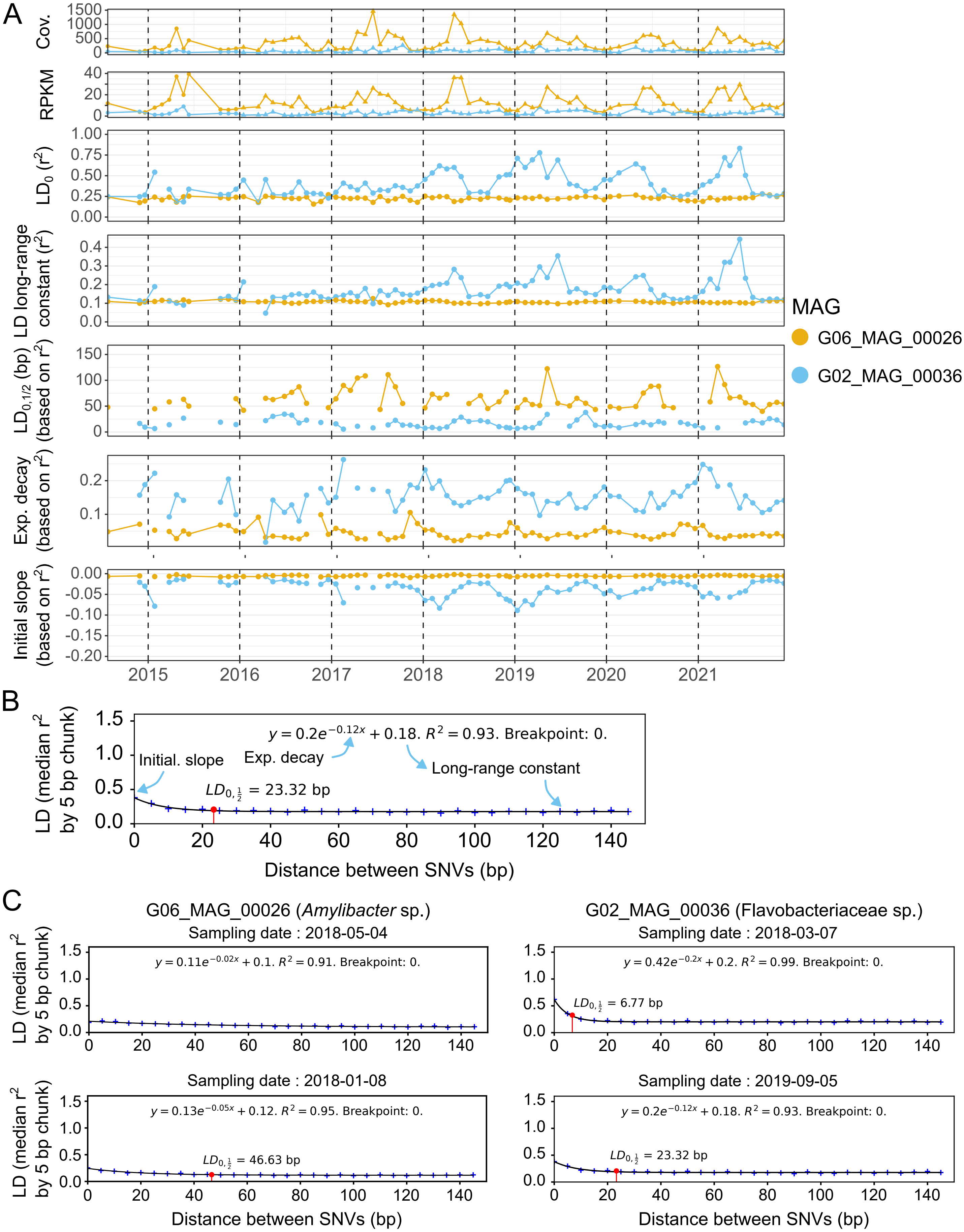


**Supplementary Figure S8**: Estimates of recombination from linkage disequilibrium (LD) decay for G06_MAG_00026 and G02_MAG_00036. A. Variations of coverage (Cov.), relative abundance (RPKM) and various estimators of LD and LD decay across the time series. $r^2$ computed by inStrain was used as the LD metric. B. Example of LD decay showing how estimators are computed in each sample. The black line is the fitted exponential, with its equation and corresponding $R^2$ displayed. C. Examples of LD decay in two samples for G06_MAG_0026 (left) and G02_MAG_00036 (right).

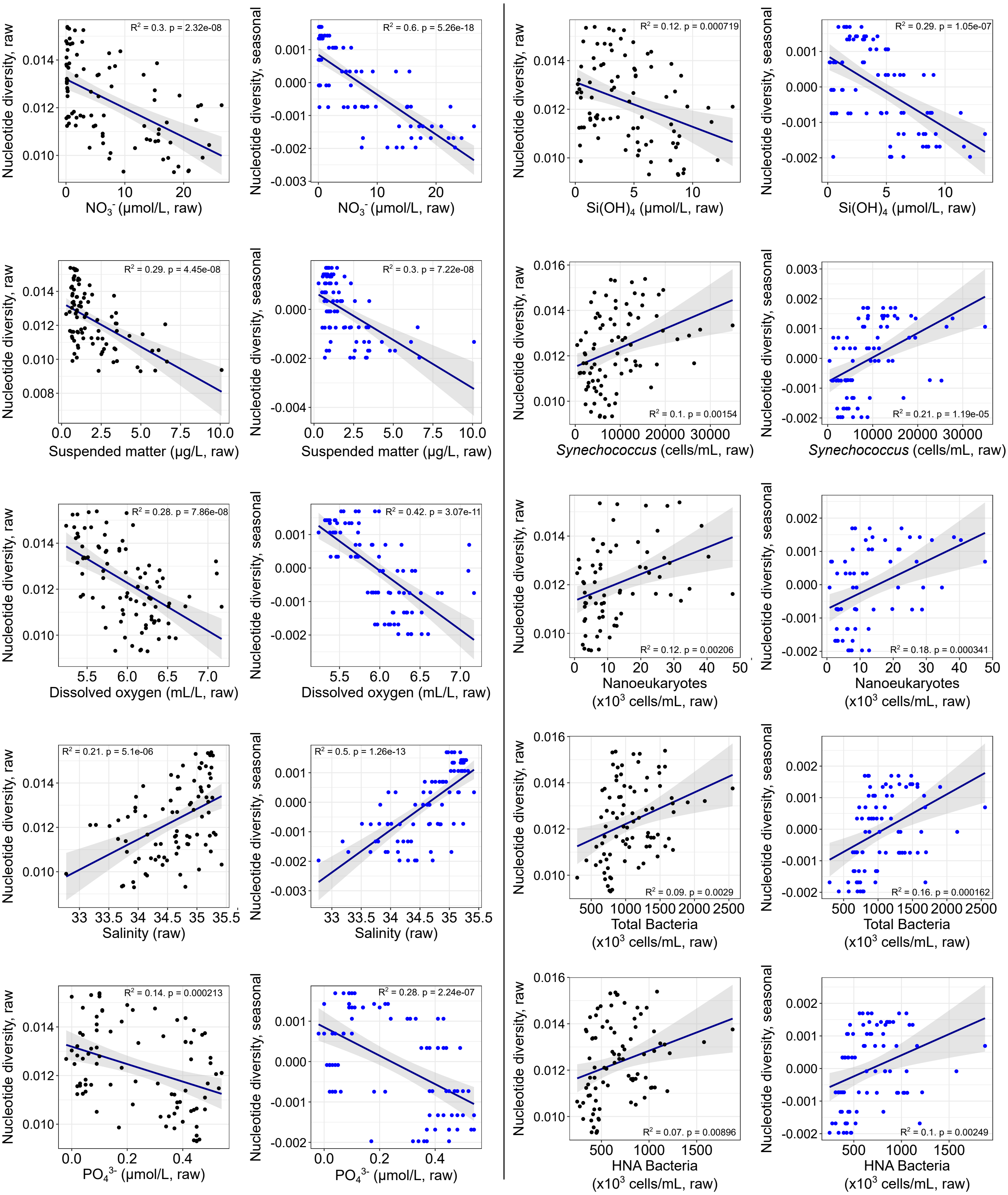


**Supplementary Figure S9**: Linear regression of G06_MAG_00026 *pstA* (gene 51_3) nucleotide diversity against all available environmental parameters. Parameters are ordered by increasing p-value (most significant parameters are shown first) from top to bottom, then left to right. For each parameter, the raw nucleotide diversity (left, black dots) and the seasonal component of nuleotide diversity (right, blue dots) are plotted against the raw value of the parameter. The blue line shows the linear regression with a 95% confidence interval. Regression $R^2$ and p-value are indicated on the graph.

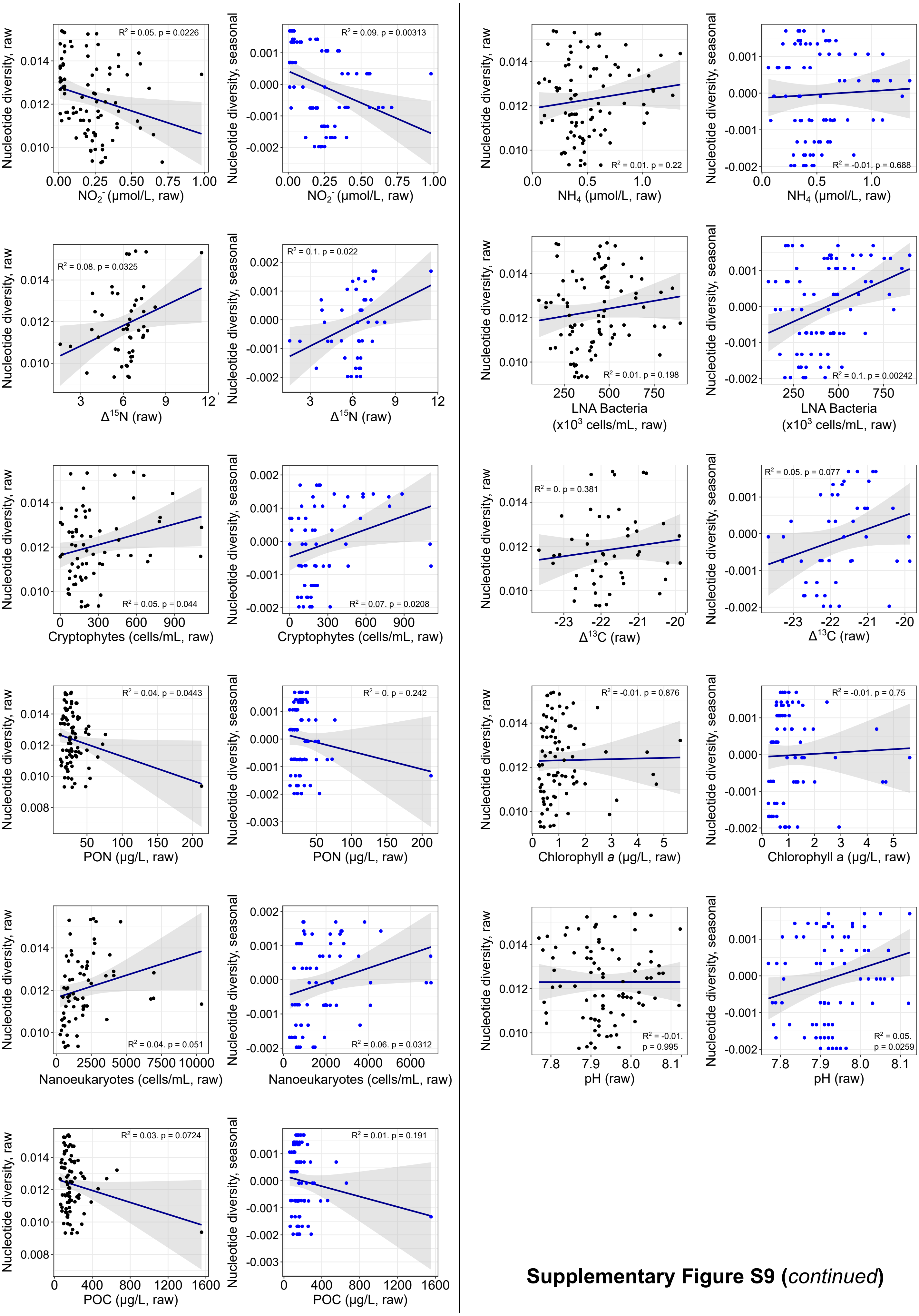


**Supplementary Figure S9 (*continued*)**

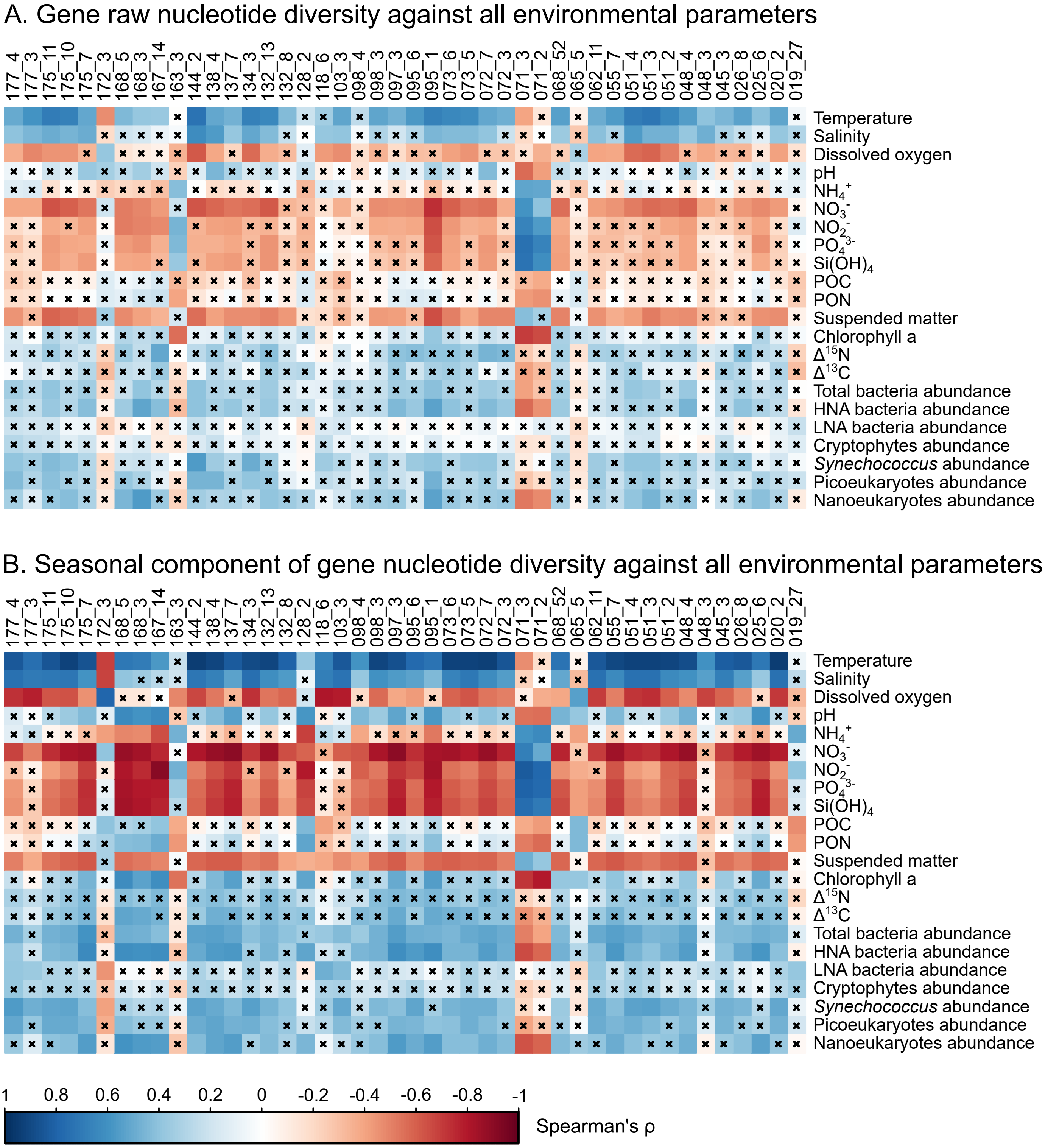


**Supplementary Figure S10**: Correlation of gene-level nucleotide diversity with all available environmental parameters for the 44 genes showing the strongest seasonal variations of nucleotide diversity. A. The raw gene-level diversity was used for rank correlation. B. The seasonal component of gene-level nucleotide diversity was extracted by the method of seasonal decomposition of time series by loess. The seasonal component was used for rank correlation. In both panels, the color indicates the value Spearman's rho, and correlations with p-values $< 0.001$ are crossed. The annotation of these genes is available in Supplementary Table S5.

Note on gene selection: the seasonality of nucleotide diversity was assessed for each gene in the genome by computing the auto-correlation at a period of 12 months (acf_12). As we noticed that changes of coverage on contig ends seemed to impact the estimation of nucleotide diversity, leading to seasonal variations, genes located on a contig end were discarded from the analysis. Among the genes not located on contig ends, we then selected those showing a significant auto-correlation (p-value $< 0.01$, Ljung-Box test) and the strongest seasonality (acf_12 > mean(acf_12)+2*sd(acf_12)), yielding the 44 genes shown here.

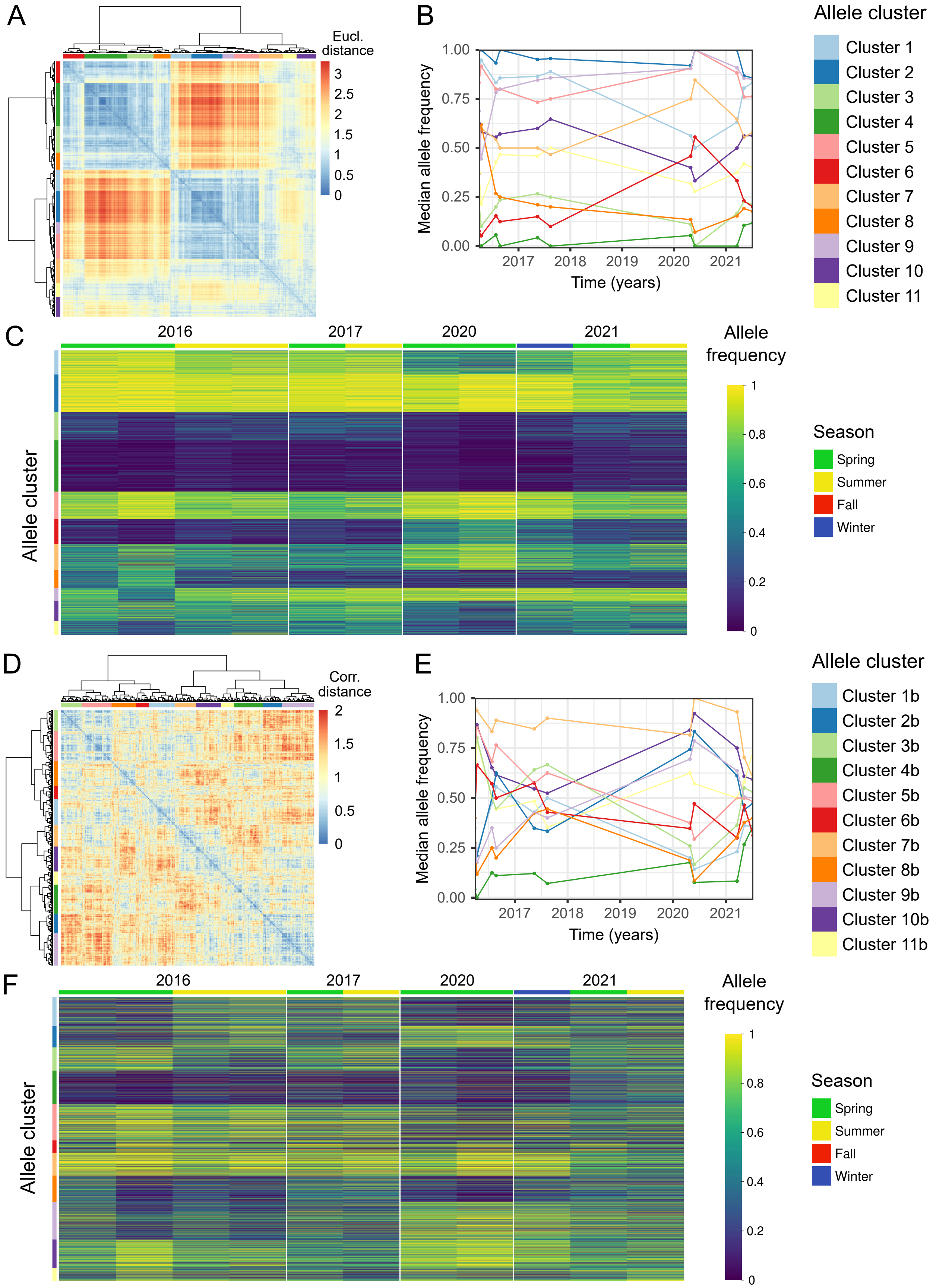


**Supplementary Figure S11a**: Classification of alleles for G04_MAG_00045. Alleles were clustered based on allele frequency profiles using Euclidean distance (A-C) or correlation distance (1 - Spearman's Rho, D-F). A. Heatmap of Euclidean distance showing the 11 clusters of alleles. Each row and each column represent an allele at an SNV position (there are multiple alleles for each SNV position). The heatmap shows random 14956 alleles out of the 74779 alleles detected (20%). B. Variation of the median allele frequency for each of the 11 clusters of alleles across time. C. Allele frequency across time for all alleles, grouped by cluster as indicated on the left. Top row depicts seasons. D-F: Same as A-C but using correlation distance.

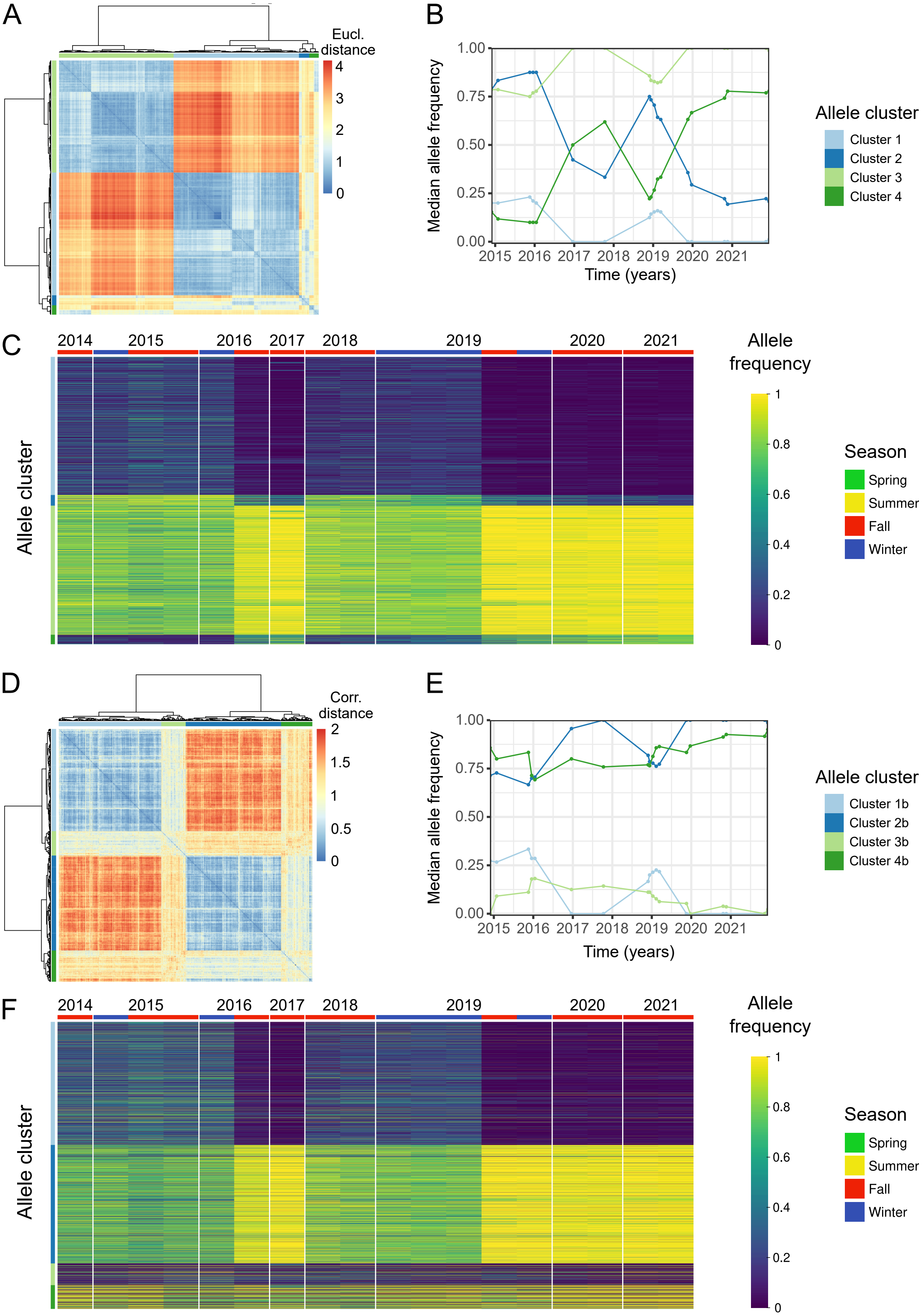



**Supplementary Figure S11b**: Classification of alleles for G09_MAG_00001. Alleles were clustered based on allele frequency profiles using Euclidean distance (A-C) or correlation distance (1 - Spearman's Rho, D-F). A. Heatmap of Euclidean distance showing the 4 clusters of alleles. Each row and each column represent an allele at an SNV position (there are multiple alleles for each SNV position). The heatmap shows random 4845 alleles out of the 24225 alleles detected (20%). B. Variation of the median allele frequency for each of the 4 clusters of alleles across time. C. Allele frequency across time for all alleles, grouped by cluster as indicated on the left. Top row depicts seasons. D-F: Same as A-C but using correlation distance.

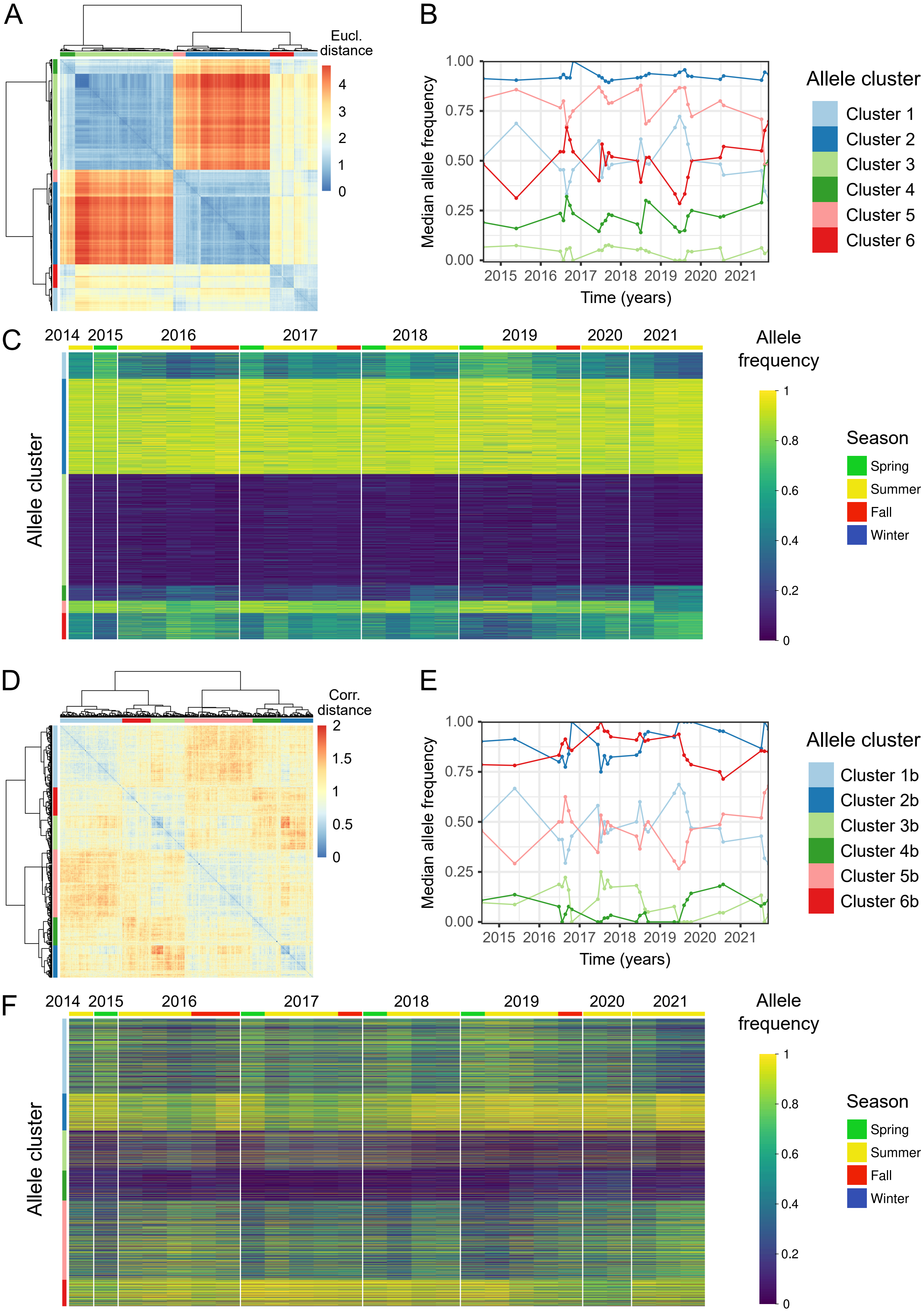


**Supplementary Figure S11c**: Classification of alleles for G02_MAG_00008. Alleles were clustered based on allele frequency profiles using Euclidean distance (A-C) or correlation distance (1 - Spearman's Rho, D-F). A. Heatmap of Euclidean distance showing the 6 clusters of alleles. Each row and each column represent an allele at an SNV position (there are multiple alleles for each SNV position). The heatmap shows random 6296 alleles out of the 31478 alleles detected (20%). B. Variation of the median allele frequency for each of the 6 clusters of alleles across time. C. Allele frequency across time for all alleles, grouped by cluster as indicated on the left. Top row depicts seasons. D-F: Same as A-C but using correlation distance.
